# Closed-loop control of cortex-wide neural dynamics

**DOI:** 10.64898/2026.12.03.771222

**Authors:** Giuseppe de Alteriis, Matthew Harvey, Filipe Machado Ferreira, Martha Davey, Shi Ying Tor, Paul Expert, Federico E. Turkheimer, Sadra Sadeh, Adil G. Khan

## Abstract

Neural population activity evolves along high-dimensional, structured trajectories thought to underlie neural computation and behaviour. Establishing that these dynamics are causally related to brain function requires steering populations along desired trajectories in real time. Here, we combined widefield calcium imaging with multi-site optogenetics to infer the ‘perturbome’, a causal map of cortex-wide connectivity. Using the perturbome, we derived the cortical controllability manifold, the subspace of trajectories that can be driven with limited input, and confirmed experimentally that activity could be steered within, but not outside, this manifold. Guided by the manifold, we then achieved, for the first time, real-time, closed-loop control of high-dimensional cortex-wide trajectories. Cortical dynamics therefore constrains which activity patterns can be written into the brain, and our approach identifies these constraints and controls trajectories within them.

## 1 Introduction

Neural computation results from the coordinated activity of large populations of interacting neurons and brain regions. Descriptions of such population activity have provided compelling accounts of neural representations and computations, both at the level of populations of single neurons [1–10] and multi-regional brain-wide networks [11–14]. In these accounts, neural population activity evolves along structured high dimensional trajectories, which are thought to be shaped not only by external inputs, but also by the dynamics of the network itself [1, 15, 16]. However, our understanding of these population dynamics is largely based on observing neural activity, and we lack a robust causal account of how high-dimensional population activity relates to brain function. Establishing such a causal relationship requires driving neural activity along desired structured trajectories in real-time.

This goal in turn requires a model of network dynamics under perturbations. This model must be grounded in a causal map of network connectivity. This map is the ‘perturbome’ [17–21]. The perturbome can be directly compared with a correlation-based ‘functional connectivity’ [22, 23] map of the same network. This would reveal whether the significantly simpler approach of measuring correlations can replace the stimulation-based approach to build an appropriate causal map.

Models incorporating network dynamics with external inputs have largely been tested with low-dimensional perturbations, limiting their predictive power [24–26]. The application of high-dimensional experimental perturbations provides the necessary richness of data to constrain high-dimensional models [27–32]. However, current approaches have not yet attempted model-guided high-dimensional experimental trajectory control.

A good causal account of network connectivity will open two key possibilities. First, a model based on causally inferred connectivity will allow the identification of trajectories the network is capable of producing, and crucially, those trajectories the network cannot practically achieve. An analogous constraint limits which activity patterns an animal can learn to generate [33], although there the limit arises from the network’s intrinsic repertoire, whereas here it arises from what external input can drive. Control theory provides the tools to uncover this controllability landscape and reveal the highly controllable and least controllable subspaces of neural activity [34, 35]. The key tool is the controllability Gramian, a matrix whose leading eigenvectors are the principal directions of controllability. Second, such a model can again leverage control theory to compute the inputs required to achieve desired trajectories [31, 36]. However, real-time steering of high-dimensional neural trajectories requires a system which can identify the optimal stimulation patterns and correct ongoing high-dimensional neural activity as it unfolds in a closed loop manner [37]. Existing closed-loop methods have been limited to low-dimensional signals, such as the activity of single neurons [25, 38, 39] or a scalar feature of population activity [40, 41], and closed-loop control of high-dimensional population activity has not been demonstrated.

Here, we show that cortex-wide activity can be steered along chosen high-dimensional trajectories in real time, but only when these trajectories lie in a controllable subspace. We developed an all-optical system that combines widefield calcium imaging with patterned optogenetic stimulation across the dorsal cortex of awake head-fixed mice, with the stimulation on each frame computed from the activity measured on the previous one. Using this system, we first mapped the cortex-wide perturbome, which was consistent across mice but differed from correlation-based functional connectivity, revealing aspects of circuit organisation that are not accessible to observational measures. Perturbational responses were largely linear and combined additively across areas, which enabled us to build a model that predicted cortex-wide responses to stimulation, within and across mice. Using optimal control theory, we then derived the controllability manifold, the subspace of trajectories that stimulation can steer most effectively, and validated its predictions in open-loop experiments. Finally, we closed the loop and drove cortex-wide activity along desired trajectories in real time. Our results pave the way for experiments in which neural trajectories are imposed, rather than observed, and thus their causal role in neural computations and behaviour is tested.

## 2 Results

### 2.1 All-optical widefield system with high-dimensional stimulation

To steer mesoscale cortex-wide activity in closed loop, we needed a system that could simultaneously measure activity across many cortical areas and perturb any chosen combination of them on the timescale of the measured dynamics. We therefore developed an all-optical system that combined widefield calcium imaging with spatially patterned optogenetic stimulation (Extended Data Fig. 1). Calcium activity was imaged from excitatory neurons expressing the indicator GCaMP6s across the dorsal cortex of awake, head-fixed mice. Perturbations were delivered as arbitrary spatial patterns of red light projected by a digital micromirror device (DMD). Patterns were registered to the Allen Common Coordinate Framework (Methods, Extended Data Figs 1d, 2a,b), so that each pattern targeted a defined set of cortical areas. We expressed the red-shifted opsin ChrimsonR in parvalbumin-positive (PV) inhibitory interneurons, so that illuminating a region activated local inhibition and suppressed the local excitatory population [42]. This allowed us to suppress any combination of areas simultaneously, with graded intensity.

Closed-loop control also requires the stimulation to track the cortical state with minimal delay. We therefore designed the system to operate in real-time in a strict sense: every step, from image acquisition to computing and delivering the stimulation pattern, was completed within a single camera frame (36 ms; Extended Data Fig. 1b). The light delivered on each frame was thus computed from the cortical state measured on the previous frame, giving a fixed latency of one frame. We achieved this with multi-threaded software that decoupled acquisition from control (Extended Data Fig. 1a,c). This architecture allowed us to measure and perturb cortex-wide activity in a continuous loop, updating the stimulation on every frame, and provided the basis for the mapping and control experiments described below.

### 2.2 Cortex-wide causal connectivity mapping

To steer cortex-wide neural trajectories, we first required a causal description of how cortical activity responds to stimulation. We therefore mapped the cortex-wide perturbome [17, 43], which is the matrix describing how perturbing each cortical area affects the activity of every other area (see Methods). Unlike correlation-based functional connectivity, which is inferred from the covariation of spontaneous activity, the perturbome directly measures the causal influence of one area on another.

To obtain the perturbome, we stimulated one cortical area at a time while imaging the whole dorsal cortex. For each stimulation site, this yielded a spatiotemporal response across all cortical areas (Fig. 1a,b; Extended Data Fig. 2d). We first characterised these responses for optogenetic step stimulations with different intensities and durations. The response of the stimulated area was negative, as expected from the optogenetic activation of inhibitory interneurons, and its amplitude depended on both the duration (Fig. 1c) and the intensity (Fig. 1d) of the pulses. Suppression of the stimulated area increased monotonically at every step, from Δ*F/F* = −0.021 to −0.055 across the six intensity levels, and from −0.003 to −0.055 across the four durations (0.1, 0.2, 0.5 and 1.0 s; mean over the 20 stimulated areas, *n* = 6 opsin-positive mice). To characterise the dynamics of the responses, we stimulated the same areas with periodic inputs at different frequencies (1, 2.5 and 5 Hz). Local perturbations drove cortex-wide waves of activity, entrained to the stimulation frequency, with a specific pattern of amplitude and phase across areas (Fig. 1e; Extended Data Fig. 3a). The amplitude of these waves decreased with increasing stimulation frequency (Fig. 1f–h). The entrained amplitude at the stimulated area fell from 0.0238 to 0.0093 and 0.0040 Δ*F/F* at 1, 2.5 and 5 Hz, respectively, corresponding to a slope of −1.11 ± 0.03 in log–log coordinates (mean ± s.e.m. of per-mouse fits; negative in 6/6 mice; *n* = 6 opsin-positive mice). Thus, slow perturbations were transmitted more effectively than fast ones.

**Figure 1:**
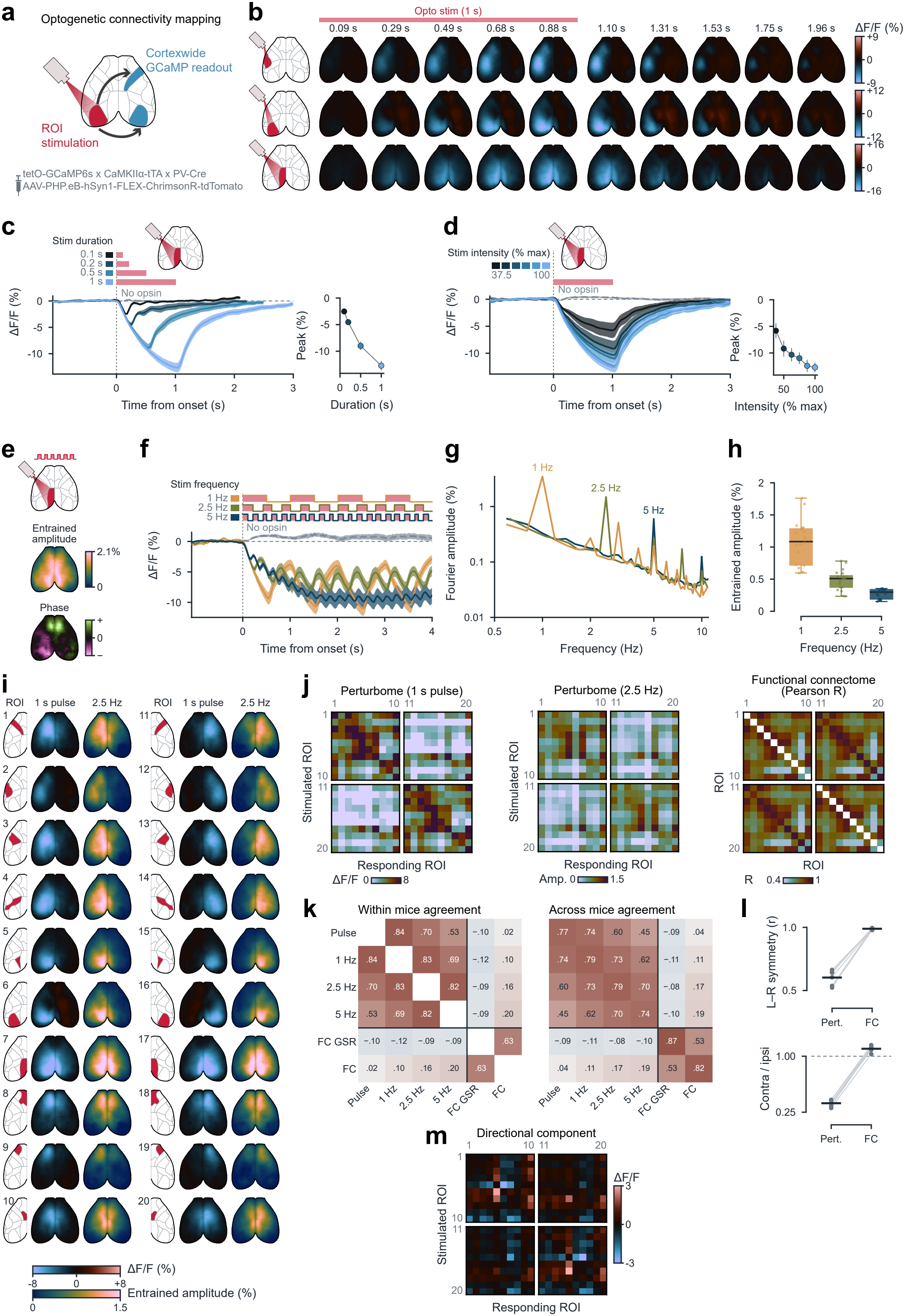
The cortical perturbome. **a** Cortex-wide causal mapping: patterned red light inhibits one area via ChrimsonR in PV^+^ interneurons while GCaMP6s reports activity across the whole dorsal cortex; all effects are opsin^+^ minus opsin^*−*^ (*n* = 6 each). **b** Group effect of stimulating three example areas, in *∼*0.2 s bins; red bar, light on. **c** Retrosplenial cortex (RSC) response to its own stimulation at increasing pulse durations (mean ± s.e.m., *n* = 6). Inset, peak Δ*F/F* versus duration. **d** As **c**, for light intensity. Inset, peak versus intensity. **e** An example 2.5 Hz square-wave drive of RSC entrains a large fraction of the dorsal cortex. Middle, entrained amplitude at 2.5 Hz; bottom, its phase, showing areas entrain at different phases. **f** RSC response to 1, 2.5 and 5 Hz drive of the same area (mean ± s.e.m., *n* = 6). **g** Mean spectrum of the stimulated area at each drive frequency (log–log); peaks are the fundamental and its harmonics. **h** Entrained amplitude rolls off with frequency. Each dot is one stimulated area (*n* = 20), averaged over the other 19 in the group-mean perturbome. Entrained amplitude is expressed as a percentage of baseline fluorescence. **i** Mean effect of a 1 s pulse and of 2.5 Hz drive for every stimulated area (rows), left and right hemispheres. Pulse maps are signed Δ*F/F* , amplitude maps magnitudes; 2.5 Hz maps are the entrained amplitude at that frequency. ROIs are numbered 1–20 (left hemisphere 1–10, right 11–20) in the order they take in the matrices of **j** and **m. j** The perturbome: rows stimulated, columns responding areas. Only significant entries (LMM with FDR correction) are non-zero (Methods). Left, 1 s pulse; middle, 2.5 Hz entrained amplitude; right, resting functional connectivity (FC) computed using Pearson correlation coefficients between ROIs. Numbers mark ROIs as in **i. k** Pearson agreement between these matrices (380 off-diagonal cells, residualised on log cortical distance), within mice (mean of the 6 same-mouse correlations) and across mice (mean of the 30 mouse pairs). The across diagonal is one object against itself in other mice, i.e. its reproducibility; within mice it is trivial and left blank. Both agreement matrices are split into a causal and a FC block. **l** Two features on which FC and the perturbome diverge. Top, left-right similarity: Pearson *r* between the ipsi- and contralateral quadrants (0.99 vs 0.61). Bottom, contralateral strength: mean∥contra∥/mean∥ipsi∥ (1.10 vs 0.37). Both higher in FC in 6/6 mice, *P* = 0.031, the floor of the exact sign-flip test at *n* = 6 (2*/*2^6^). **m** Directional component of the perturbome *K* = (*P* − *P* ^T^)*/*2 (group mean); ROIs numbered as in **i**.

To compute the perturbome, we then assembled the responses of all areas to the stimulation of each site into a matrix (Fig. 1i), where the entry *i* → *j* indicates how much perturbing area *i* causally affects area *j*. To isolate opsin-mediated effects, we compared the responses of opsin-expressing mice with those of opsin-negative controls, and only considered as causal the responses that were significantly larger in opsin-positive animals [42]. Significance was assessed with a linear mixed-effects model, with Benjamini-Hochberg correction for the false discovery rate (Methods; Extended Data Fig. 2d,e).

To rule out that area-to-area perturbation effects are an artefact of light scattering, we directly imaged the spread of the stimulation light in a perfused mouse brain, using the same red light as in our optogenetic experiments, and a red-excitable fluorescent dye infused throughout the cortex. The light delivered was well localised to the desired target, with low spatial scattering compared to the distances across ROIs. Light scattering is therefore unlikely to account for the measured perturbational connectivity (Extended Data Fig. 2b,c).

We computed the perturbome both for pulse stimulations (pulse perturbome) and for periodic stimulations at all frequencies (frequency dependent perturbome) (Fig. 1j; Extended Data Fig. 3b). The pulse perturbome’s entry *i* → *j* is the mean effect of perturbing ROI *i* on *j*, in Δ*F/F*. The frequency dependent perturbome’s entry *i* → *j*, at a specific stimulated frequency *f* , is the entrained amplitude on *j* when *i* is driven at that frequency (see Methods). We then assessed the reliability of the perturbome. The pulse perturbome and the frequency-dependent perturbomes were highly consistent with each other, both within and across mice (Fig. 1k), indicating that the perturbome is a robust property of the cortical network rather than of a specific stimulation protocol or animal.

### 2.3 Causal connectivity is different from functional connectivity

We next investigated whether the perturbome captures information about cortical organisation that is not available from observational measures. This was to assess if a functional connectivity map can replace the causal stimulation approach to build a model of perturbational dynamics. To address this question, we directly compared the perturbome with functional connectivity (FC), which we computed as the correlation coefficient between the activity of pairs of areas during separate sessions of spontaneous activity, both with and without global signal regression (Fig. 1j).

Despite the reliability of the perturbome, it differed from FC in two key respects. First, the perturbome was more local and more confined to a single hemisphere. FC showed strong inter-hemispheric connections, and its ipsilateral and contralateral quadrants were highly similar to each other, whereas the perturbome was dominated by ipsilateral interactions (Fig. 1l). Contralateral strength (mean of all connections) was 110% of ipsilateral strength in FC, but only 37% in the perturbome. Similarly, the ipsilateral and contralateral quadrants were nearly identical in FC, but only moderately similar in the perturbome (*r* = 0.99 versus 0.61). FC exceeded the perturbome on both features in 6/6 mice (two-sided exact sign-flip permutation over the 2^6^ = 64 sign assignments, *P* = 0.031; Hedges *g* = +10.2 and +8.2, respectively). Second, the perturbome can reveal the direction of interactions between areas. FC is symmetric by construction, as the correlation between areas *i* and *j* is the same as between *j* and *i*. The perturbome, in contrast, measures the effect of perturbing *i* on *j* separately from the effect of perturbing *j* on *i*, and can therefore contain an asymmetric, directed component. To test whether such a component was present, and not simply a result of measurement noise, we extracted the asymmetric part of the perturbome and assessed its reproducibility (Fig. 1m). The asymmetric component was reproducible within mice, between the pulse and the frequency protocols (average *r* = 0.82; Mantel permutation test, *P <* 10^*−*4^), and was consistent across mice (leave-one-out mean *r* = 0.84). Taken together, these results show that the perturbome provides a reliable estimate of a causal and directed map of cortico-cortical interactions, which is more local, more uni-hemispheric and more asymmetric than functional connectivity, and therefore reveals aspects of cortical organisation that are not accessible to purely observational measures [44]. Thus, a correlation-based functional connectivity map cannot replace the causal stimulation-based approach to build a causal model of perturbational dynamics, which in turn is needed for control of population trajectories.

### 2.4 Responses to perturbations are well described by linear dynamics

To steer cortical activity along desired trajectories, we need not only to describe how the cortex responds to stimulation, but also to predict its responses to new patterns of input. We therefore asked whether perturbational responses could be captured by a simple model of cortical dynamics. As a first step, we tested whether a linear model was sufficient. We described the cortex as a linear dynamical system (see Methods),

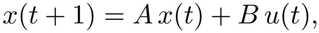

where *x*(*t*) is the cortex-wide activity state at time *t* (one entry per cortical area), and *u*(*t*) is the multidimensional optogenetic input.

We fitted the model to the responses evoked by single-area, single pulse perturbations, and evaluated its performance on held-out responses. The linear model predicted held-out responses with high accuracy (Fig. 2a,b). The cross-validated accuracy was *R*^2^ = 0.82 ± 0.02 (mean ± s.e.m. over *n* = 6 opsin-positive mice; range 0.75–0.87). To test whether this accuracy reflected the specific structure of the responses, we compared it with two null models, in which either the identity of the cortical areas was shuffled (spatial null) or the input was shifted in time relative to the response (temporal null). Both nulls performed far worse than the model (mean *R*^2^ ≈ −0.28 and −0.47, respectively). These results indicate that cortical responses to perturbations are well approximated by linear dynamics.

**Figure 2:**
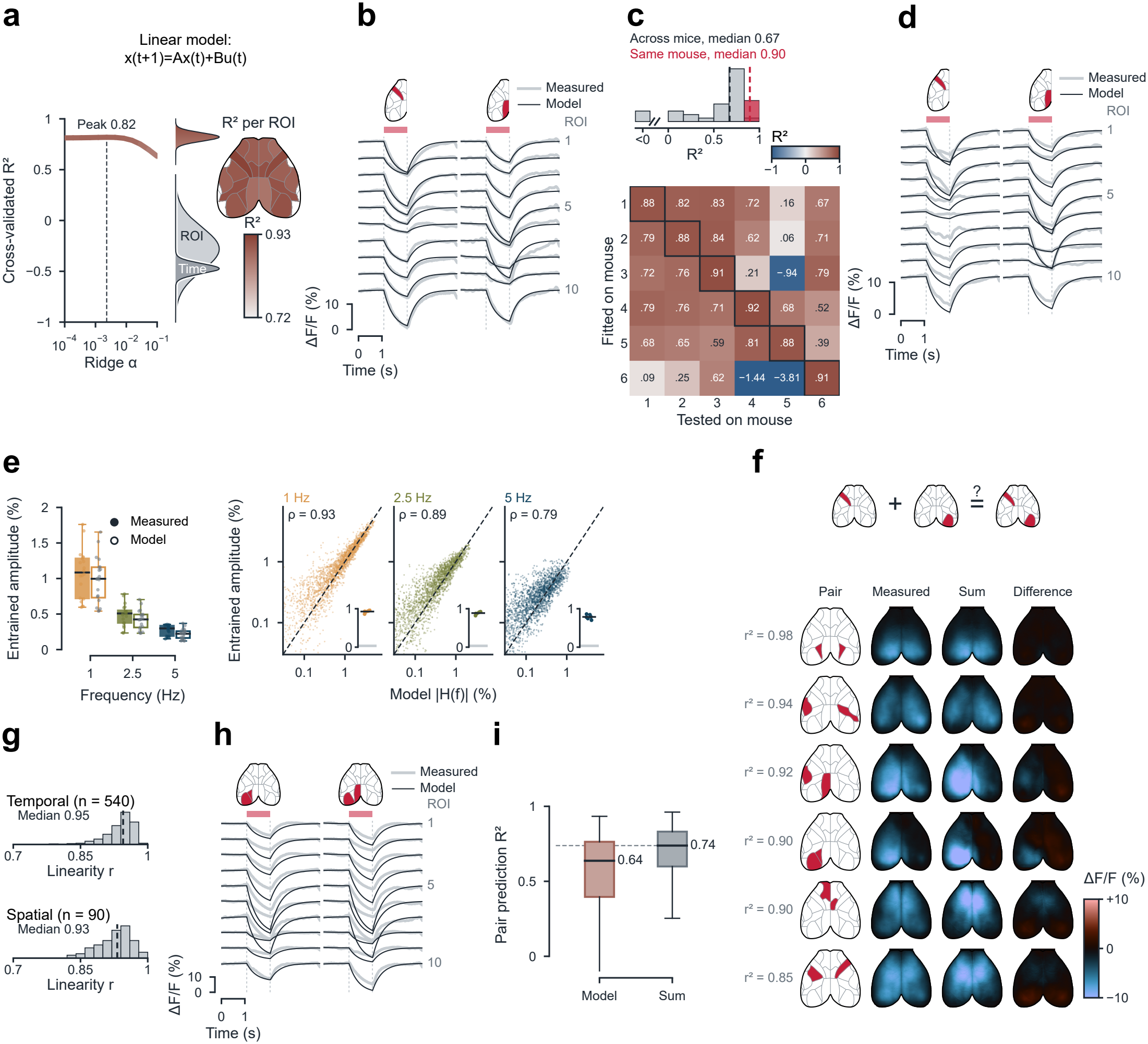
Linear Model. **a** A per-mouse linear model (*x*_*t*+1_ = *Ax*_*t*_ + *Bu*_*t*_, 20 ROIs) of the evoked response. Held-out *R*^2^ versus ridge *α*, line coloured by *R*^2^; dashed line, best *α*. Right, across-mouse densities for the model and for the two nulls (ROI-shuffle, input time-shift). Side, in-sample *R*^2^ per ROI. *R*^2^ = 0.82 ± 0.02 (*n* = 6). **b** Measured (gray) and free-run model (black) responses to two example stimulations, left-hemisphere ROIs (numbered as in Fig. 1), one mouse. **c** Across-mice validation: entry (*i, j*) is the *R*^2^ of the model fitted on mouse *i* and tested on mouse *j*, hence asymmetric; boxed diagonal, same-mouse fit. Top, histogram of the *R*^2^ of the 30 across-mouse pairs (gray, median 0.67, 21/30 above 0.5; negative values pooled as *<*0) against the same-mouse values (red, 0.90). **d** As **b**, for one across-mouse pair (here *R*^2^ = 0.72). **e** The pulse-fitted model predicts the frequency domain it was not fitted on. Left, the roll-off: entrained amplitude of the measured (filled, as in Fig. 1h) and modelled (open) responses at each drive frequency, each dot one stimulated area (*n* = 20). Right, analytic *∥H*(*f*)∥ against the measured entrained amplitude at 1, 2.5 and 5 Hz (6 mice × 380 edges each, log–log, dashed unity line); Spearman *ρ* = 0.93, 0.89 and 0.79. Insets, per-mouse *ρ* (dots, mean bar) against the Mantel permutation null (gray band, 95th percentile), *P* = 0.001 at every frequency. **f** Six example area pairs: measured two-area response, sum of the two single-area responses, and their difference (summed − measured; red supralinear, blue sublinear). Per-row *r*^2^ at left. **g** Linearity *r* between summed and measured over all pairs: spatial, on maps (*n* = 90, median 0.93), and temporal, on traces (*n* = 540, median 0.95). **h** Measured and model responses for two example pairs, as **b. i** When provided the paired (two-area) input, the model predicts the experimental response to this pair of inputs at *R*^2^ = 0.64 (**h**), against the 0.74 ceiling (dashed line) set by summing the measured single-area responses (*n* = 540 mouse × pair).

We next asked whether this linear description was specific to each animal, or whether it captured properties of the cortical network that are shared across mice. To test this, we trained the model on the responses of one mouse and used it to predict the responses of another mouse, and repeated this for all pairs of mice (Fig. 2c,d). The across-mice prediction had a median accuracy of *R*^2^ = 0.67 (30 ordered mouse pairs), with *R*^2^ *>* 0.5 in 21 of the 30 pairs. This was well above the spatial and temporal nulls (*R*^2^ = −1.05 and −1.08, respectively; *P* = 0.002). Finally, we asked whether the model could also capture the observed frequency-dependent responses (Fig. 1h), despite not having been trained on the periodic stimulation data. We computed the transfer function of the model, *∥H*(*f*)∥, which predicts the amplitude of the response of each area when another area is driven at frequency *f* , and compared it with the measured frequency-dependent perturbome (Fig. 2e). The predicted and measured perturbomes were highly correlated at all frequencies (Spearman *ρ* = 0.93, 0.89 and 0.79 at 1, 2.5 and 5 Hz, respectively; Mantel test with 1000 permutations of area labels, *P* = 0.001 at every frequency, null *ρ* ≈ 0; *n* = 6 opsin-positive mice). This confirmed that the model appropriately captured the perturbational network dynamics across a range of frequencies.

Taken together, these results suggest that cortex-wide responses to perturbation are well described by a linear dynamical model, which generalises across animals and captures the frequency dependence of the responses.

### 2.5 Responses to multi-site stimulation combine linearly

The model described above was fitted to responses evoked by stimulating one area at a time. Multidimensional control, however, requires stimulating several areas simultaneously, and a model fitted to single-area perturbations is not guaranteed to predict the responses to such combined inputs. In particular, if the responses evoked by different areas interacted nonlinearly, the response to a combined stimulus could not be inferred from the responses to its components. We therefore asked whether the responses to separate inputs superpose, that is, whether the cortex-wide response to stimulating two areas together corresponds to the sum of the responses to stimulating each area alone (Fig. 2f).

To test this, we stimulated all possible pairs of anterior areas, as well as all possible pairs of posterior areas (see Methods for list of areas), and compared the response evoked by stimulating both areas of a pair together with the sum of the responses evoked by stimulating each of them alone. We quantified their similarity both in space, as the correlation between the cortex-wide response maps, and in time, as the correlation between the temporal profiles of the responses. The combined responses were highly similar to the sum of the individual responses (Fig. 2g). The spatial correlation was *r* = 0.93 (median over the 90 pairs; range 0.84–0.99), and the temporal correlation was *r* = 0.95 (median over 6 mice × 90 pairs; *n* = 6 opsin-positive mice). These results indicate that responses to multi-site stimulation are, to a large extent, additive.

We next asked whether the linear model, which was fitted only on single-area stimulation, could predict the responses to paired stimulation (Fig. 2h,i). To provide an upper bound on performance, we computed a ceiling, in which the response to paired stimulation was predicted from the sum of the measured single-area responses, rather than from the model. The model predicted the responses to paired stimulation with high accuracy (within-mouse *R*^2^ = 0.64, median over 6 mice × 90 pairs), close to the ceiling (*R*^2^ = 0.74). The model therefore captured most of the variance that can be explained by additive combination of single-area responses, without being fitted on any paired stimulation.

Although responses were largely additive, we observed systematic deviations from linearity in some areas (Extended Data Fig. 4a). To characterise these deviations, we analysed the difference between the response to paired stimulation and the sum of the individual responses across cortical areas (Extended Data Fig. 4b,c). The strongest sublinear interactions were found in motor areas, while the strongest supralinear interactions were found in visual areas.

Taken together, these results suggest that cortical responses to multi-site stimulation are, to a good approximation, additive, and can be predicted by a linear model fitted on single-area perturbations. This model can therefore be used to compute how inputs to multiple areas should be combined into spatiotemporal patterns to steer cortex-wide dynamics.

### 2.6 Design of stimulation patterns for desired trajectories

Having established that perturbational responses are well described by a linear model, and that responses to multiple inputs combine additively, we next investigated how to design the stimulation needed to steer cortical activity along a desired trajectory. We formulated this as the following optimal control problem (Fig. 3a): given an initial state *x*_0_, find the multidimensional optogenetic input *u*(*t*) that drives the activity of the cortex as closely as possible along a target trajectory *X*_des_.

**Figure 3:**
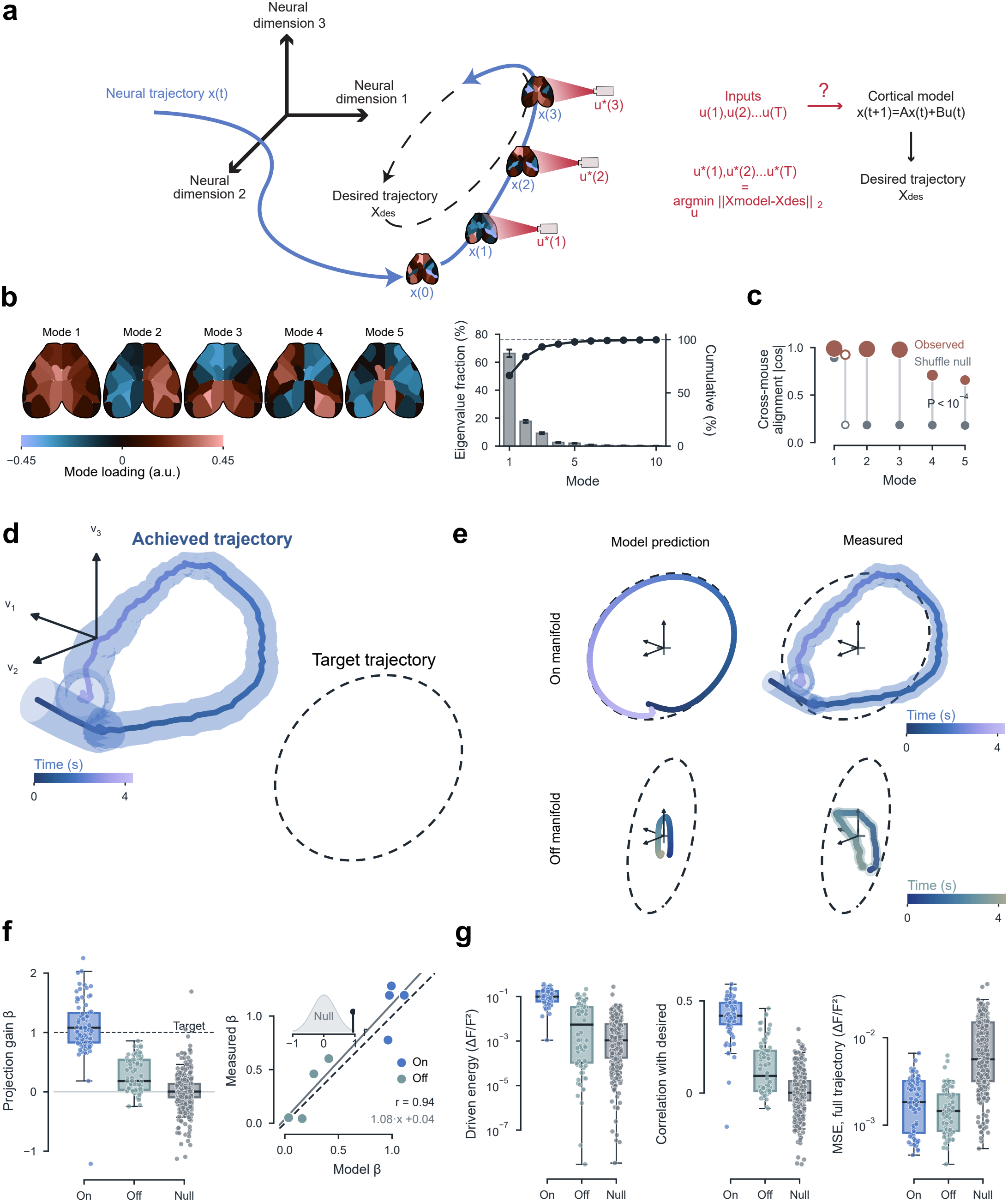
The cortical controllability manifold. **a** From the fitted model, the controllability Gramian 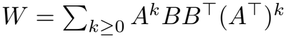 ranks directions in cortical state space by how easily they are reached. The feedforward input for a desired trajectory *X* is the bounded least-squares solution min_*u*_ 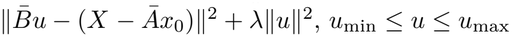. **b** Left, the 5 leading Gramian eigenvectors mapped on the cortex (one loading per ROI; sign arbitrary). Right, eigenvalue fraction per mode (bars, mean ± s.e.m., *n* = 6) and cumulative (line). **c** The same modes recur in every animal. Cross-mouse alignment ∥ cos ∥ (warm) against an ROI-label shuffle null (gray), over the 15 mouse pairs: 0.99, 0.985 and 0.979 for modes 1–3 (null 0.89, 0.18, 0.18), all *P <* 10^*−*4^ (10^4^ permutations). Open markers, mode 1 with the global component removed (0.93 vs 0.19) i.e. the alignment is not merely whole-cortex covariation. **d** One open-loop drive of an on-manifold target, in true Δ*F/F* with the DC offset kept (one mouse, *n* = 18 trials; tube, s.e.m. over trials). Achieved (blue) versus desired (dashed): the trajectory was reproduced at the requested amplitude (5.9% versus 5.4% RMS; *r* = 0.71, *β* = 0.77), but it was 15.6% Δ*F/F* off target, because the requested −37.5% baseline was reached only to −22.1% (the baseline lies outside the frame). **e** The same trajectories de-meaned and scaled by the desired RMS. On-manifold (top) and off-manifold (bottom) targets, model (left) and measured (right). Shading, s.e.m. over trials. The target shape was reproduced in the on-manifold, but not in the off-manifold ellipsoid. **f** Left, projection gain *β* per trial for on-manifold, off-manifold and null (unstimulated) trials (*n* = 74 trials, 4 mice; dashed, *β* = 1): 1.11 ± 0.11 versus 0.29 ± 0.14 (mean ± s.e.m. over mice, 4/4 mice, per-mouse rank-sum *P* ≤ 4.8 × 10^*−*6^). Right, measured *β* against the *β* the model predicts for the same target (8 targets, 2 per mouse): measured = 1.08× predicted + 0.04, *r* = 0.94. Inset, *r* against a shuffled-pairing null. **g** The remaining measures, same trials. Driven energy at matched input energy (on/off gain 3–271×, *P* ≤ 1.6 × 10^*−*6^) and correlation with the desired trajectory (0.41 ± 0.03 versus 0.13 ± 0.07, *P* ≤ 8.8 × 10^*−*6^; both 4/4 mice, per-mouse rank-sum) were both higher in the on-manifold condition. MSE on the full trajectory was not different in on- vs off-manifold, because the achieved trajectories were substantially shifted from the target.

For a linear system, this problem has a simple solution (Supplementary Information, Appendix 1). Since the activity at each time step depends linearly on the inputs delivered at previous steps, the whole trajectory over a given time horizon, *X* = [*x*_1_; *x*_2_; … ; *x*_*T*_], can be written as a linear function of the stacked inputs, *X* = **B** *U* , where the matrix **B** describes how the input at each time step affects the activity at all later time steps. The optimal input is then the one that minimises the distance between the actual and the target trajectory,

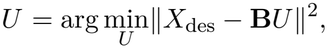

subject to bounds on the input and a penalty on its energy (Methods). This is a convex quadratic optimisation problem, which has a unique global solution and can be solved efficiently [45, 46]. This framework therefore allowed us to compute the stimulation pattern for any target trajectory.

### 2.7 Optimal control theory reveals a cortical controllability manifold

Finding an optimal input, however, does not guarantee that the target trajectory can actually be reached. In physical systems, some directions of activity are easy to drive, while others require inputs so large that they cannot be delivered in practice. This is particularly relevant for optogenetic stimulation, where the input is limited in intensity. We therefore asked which trajectories of cortical activity can be reached with limited input energy. To address this, we computed the controllability Gramian of the model (Methods), a matrix which describes how strongly each direction in the space of cortical activity can be driven by the inputs. The eigenvectors of the Gramian define the controllable directions (modes) of the system, and the associated eigenvalues indicate how controllable each mode is. Specifically, the minimum input energy, ∑_*t*_ *u*^*⊤*^(*t*) *u*(*t*), required to drive the system along a given eigenvector is inversely proportional to its eigenvalue. Modes with large eigenvalues can therefore be controlled with small inputs, whereas modes with small eigenvalues require large inputs.

The eigenvalue spectrum of the Gramian was steep, indicating that a small number of modes were much more controllable than the rest (Fig. 3b). Moreover, the leading modes were highly similar across animals (Fig. 3c). Across the 15 pairs of mice, the first three modes were almost perfectly aligned (∥ cos ∥ = 0.990, 0.985 and 0.979 for modes 1, 2 and 3, respectively; *P <* 10^*−*4^, 10^4^ permutations, the bound set by the number of shuffles). The first mode corresponded to a global mode, in which all areas change together, and was therefore expected to be partly aligned even by chance (null ∥ cos ∥ = 0.891), whereas the null alignment of modes 2 and 3 was much lower (∥ cos ∥ = 0.184 for both). To ensure that the consistency across mice was not simply due to the global mode, we repeated the analysis after removing it, and found that the alignment remained high (0.925, versus a null of 0.185). Similar results were obtained when the leading modes were compared as a subspace, rather than one by one (see Methods). The subspace spanned by the five most controllable modes was highly aligned across mice (0.975, versus a null of 0.504; *P <* 10^*−*4^), with principal angles of 2.6°–23.7°, compared with 39°–85° for random subspaces.

Based on these results, we defined the cortical controllability manifold as the subspace spanned by the leading eigenvectors of the Gramian, namely, the subspace in which trajectories of cortical activity can be controlled with low input energy. In practice, we included in the manifold the leading modes that together accounted for 97.5% of the sum of the Gramian eigenvalues (5.3 ± 1.0 modes on average, range 4–7), and considered the remaining modes as off-manifold (14.7 ± 1.0 modes on average, range 13–16).

This framework made a testable prediction: a trajectory confined to the controllability manifold should be reachable, whereas the same trajectory reoriented along weakly controllable directions should not. To test this, we defined target trajectories as ellipses lying either within the manifold (on-manifold) or outside it (off-manifold), and used the optimal control approach described above to compute the inputs needed to steer activity along them.

We first tested in simulation whether the optimal inputs drove activity in the model as predicted (Fig. 3e). To quantify how well each target was achieved, we projected the activity onto the target trajectory and expressed the result in units of the target, giving a projection gain, *β. β* = 1 indicates that the target trajectory was reproduced with the desired amplitude (Methods). We used *β* because it isolates the activity along the target direction and normalises it by the target amplitude. Trajectories lying within the controllability manifold were tracked accurately (*β* = 1.01 ± 0.04, mean ± SEM), whereas trajectories along weakly controllable directions were tracked poorly (*β* = 0.22 ± 0.08).

Taken together, these results provide a framework to compute the optogenetic input required to steer cortical activity along a desired trajectory, and identify the cortical controllability manifold. They also suggest that not every target trajectory is equally reachable: trajectories within the manifold can be reached with low input energy, whereas trajectories outside it require prohibitively large inputs and are, in practice, uncontrollable. We next tested predictions from this framework experimentally.

### 2.8 Open-loop control of cortex-wide neural dynamics

Our framework made two experimental predictions. First, that cortical activity can be driven along trajectories within the controllability manifold more effectively than along trajectories outside it, and second, that the inputs computed from the model are sufficient to achieve this. To test these predictions on a new group of mice (*n* = 4 mice), we performed open-loop control, in which the inputs were computed offline from the model and then delivered without any real-time correction. For each mouse, we defined two target ellipsoid trajectories, along directions either within (on-manifold) or outside (off-manifold) the controllability manifold, and computed the stimulation patterns needed to drive them. On- and off-manifold target trajectories were scaled to have the same stimulation energy, i.e. the energy required to achieve the target trajectory. We chose ellipsoids as the simplest multidimensional, time-varying trajectory sufficient to test the on- versus off-manifold prediction. This open-loop approach was able to drive the desired shape of the ellipsoid, but substantially shifted from the target (Fig. 3d, example session). To isolate and compare the achieved shape of the driven trajectory across mice, we de-meaned and scaled the activity by the desired RMS (Fig. 3e, example session).

Cortical activity was driven much more effectively along on-manifold compared to off-manifold targets. To quantify how well each target was achieved, we projected the evoked activity onto the target trajectory and computed the gain, *β*, defined above (Fig. 3f; *β* = 1.11 ± 0.11 on versus 0.29 ± 0.14 off, mean ± s.e.m.; on *>* off in 4/4 mice; per-mouse two-sided rank-sum test, *P* ≤ 4.8 ×10^*−*6^). Moreover, the achieved gain was quantitatively predicted by the model. Across all eight targets, the measured gain closely followed the gain predicted by the model, along a line with a slope close to one (Fig. 3f; *β*_measured_ = 1.08 *β*_predicted_ + 0.04, *r* = 0.94).

We obtained similar results with two further measures (Fig. 3g). The correlation between the achieved and the desired trajectories was higher for on-manifold targets (*r* = 0.41 ± 0.03 on versus 0.13 ± 0.07 off, mean ± s.e.m.; on *>* off in 4/4 mice; per-mouse two-sided rank-sum test, *P* ≤ 8.8 × 10^*−*6^. The null was unstimulated trials and had a mean correlation indistinguishable from zero). Similarly, for the same input energy, on-manifold stimulation evoked much larger responses, with an output energy between 3 and 271 times greater than off-manifold stimulation across mice (on *>* off in 4/4 mice; per-mouse two-sided rank-sum test, *P* ≤ 1.6 × 10^*−*6^).

On-manifold targets performed better on all the measures we examined, with one exception: the overall mean squared error (MSE) between the target and the achieved trajectory was not lower for on-manifold targets (Fig. 3g). This resulted from the achieved on-manifold trajectory following an ellipsoid shape, but shifted from the target trajectory location (Fig 3d). This displacement of the achieved trajectory is expected for open-loop control, since the inputs are computed in advance and cannot correct for deviations of the activity from the target, for instance due to ongoing cortical activity or trial-to-trial variability. Reducing these deviations requires reading out the activity in real time and updating the stimulation accordingly, that is, closed-loop control.

Taken together, these results confirm experimentally that cortical activity can be driven along trajectories within the controllability manifold, but much less effectively outside it, as predicted by our model. Since the manifold is determined by the dynamics of the cortex, rather than by the specific stimulation pattern, these results suggest that the limits of cortical controllability largely reflect the organisation of the cortical network itself.

### 2.9 Closed-loop control of cortex-wide neural dynamics

Open-loop control drove cortical activity along on-manifold trajectories, but it could not correct deviations from the target, as the inputs were computed in advance. We therefore asked whether reading out cortical activity in real time, and using it to update the stimulation, would allow cortical activity to follow the target trajectory more precisely. To this end, we developed a real-time algorithm that, on each frame, measured the cortex-wide state *x*(*t*) and computed the error relative to the target trajectory, *e*(*t*) = *x*_des_(*t*) − *x*(*t*), which was then used to update the optogenetic input (Fig. 4a; Extended Data Fig. 5a).

**Figure 4:**
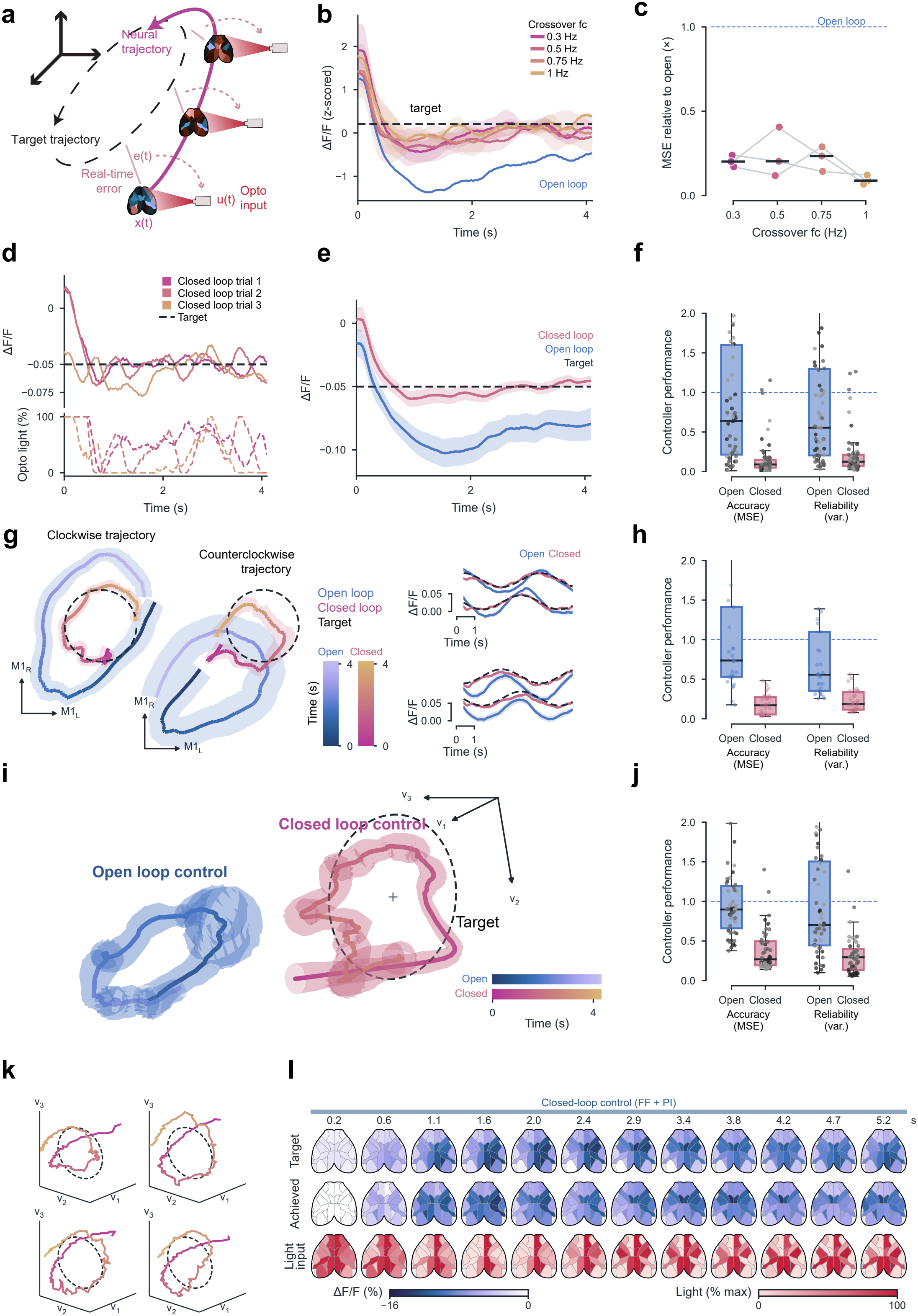
Closed-loop control of cortex-wide neural dynamics. **a** The control loop: cortical activity is read out in real time, its error against the target trajectory is computed frame by frame, and a controller corrects the light delivered on the next frame. **b** Single-area (SISO) control with four PI controllers designed at crossover frequencies of 0.30, 0.50, 0.75 and 1.00 Hz (shades), against open-loop feedforward (blue) and the target (dashed). Each mouse was z-scored, lines and shading show the mean ± s.e.m. over mice (*n* = 3). **c** Tracking error of each controller as a fraction of that mouse’s own open-loop error; one line per mouse (*n* = 3), bar, median. Every controller was better than open loop in every mouse (median fold 0.20–0.09). **d** Three closed-loop trials of the chosen controller holding one area (Somatosensory Right) at a fixed target; below, the light the controller delivered (projector units). **e** Mean ± s.e.m. over trials (1 example mouse, 20 open, 20 closed) for the same area: closed loop settles on the target, open-loop feedforward overshoots and is more variable. **f** Accuracy (MSE) and trial-to-trial variability, each trial as a fold of its own mouse’s open-loop mean. Closed loop reached 15% of open-loop error and 19% of its variability (geometric mean, 3/3 mice). Per-mouse rank-sum – MSE *P* = 2.3 × 10^*−*5^, 7.6 × 10^*−*6^, 2.7 × 10^*−*2^; variability *P* = 2.0 × 10^*−*5^, 5.9 × 10^*−*5^, 9.6 × 10^*−*2^. **G** Two-dimensional control: M1_*L*_ against M1_*R*_ steered clockwise and counter-clockwise around a target circle (dashed), open loop in blue and closed loop in pink, each shaded light-to-dark with time; ribbon, s.e.m. Right, the same two areas over time. One example mouse. **h** As **f**, per direction. Closed loop reached 25% and 11% of open-loop error (CW, CCW) and 28% and 18% of its variability; rank-sum *P* ≤ 1.2 × 10^*−*5^ (MSE) and *P* ≤ 1.5 × 10^*−*4^ (variability). **i** Cortex-wide control: all 20 areas steered at once along a target trajectory (dashed), shown in the three leading Gramian modes (as Fig. 3e), open loop (blue) against closed loop (pink), each shaded with time; tube, s.e.m. over trials. One example mouse. **j** As **f**, for cortex-wide control: 33% of open-loop error and 30% of its variability (3/3 mice). Per-mouse rank-sum – MSE *P* = 6.6 × 10^*−*6^, 7.5 × 10^*−*6^, 9.8 × 10^*−*3^; variability *P* = 1.9 × 10^*−*5^, 1.5 × 10^*−*4^, 8.4 × 10^*−*4^. **k** Four example single closed-loop trials, shown as in **i. l** One closed-loop trial projected onto the cortex: the target trajectory, the achieved response of the cortex, and the light the controller applied, sampled across the run. Target and achieved share the same scale.

The input combined two components (Methods):

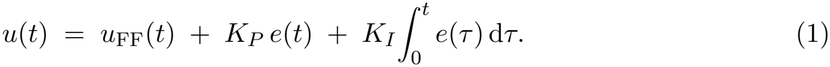

The first term, *u*_FF_(*t*), is the feedforward input computed offline, as in open-loop control, and provides the bulk of the input needed to drive the target trajectory. The remaining terms constitute a proportional–integral (PI) controller, which corrects deviations from the target in real time. The proportional term, with gain *K*_*P*_ , responds to the current error, whereas the integral term, with gain *K*_*I*_, accumulates the error over time and therefore corrects persistent offsets that the proportional term would leave.

We first tested this approach in the simplest setting, namely, controlling the activity of a single cortical area with stimulation of the same area (single-input single-output, SISO, control), where the target was a constant level of activity (Fig. 4b-f). Rather than tuning the controller by trial and error, we used the model of cortical dynamics (*A, B*) to characterise the gains *K*_*P*_ and *K*_*I*_ and identified the value for each mouse that should give the best performance (Extended Data Fig. 5b–d; Supplementary Information, Appendix 2). We confirmed these predictions experimentally (Fig. 4b,c; Extended Data Fig. 5e). With these optimal gains, closed loop control was successful, and the stimulation varied from trial to trial in real time, following the error between the measured and the target activity (Fig. 4d; Extended Data Fig. 5f). Closed-loop control brought cortical activity much closer to the target than open-loop control (Fig. 4e,f). The mean squared error (MSE) under closed-loop control was 15% of the open-loop value (geometric mean of the per-mouse closed÷open ratio, 0.15; lower in 3/3 mice; per-mouse trial-level *P* = 2.3 × 10^*−*5^, 7.6 × 10^*−*6^ and 2.7 × 10^*−*2^; *n* = 3 mice, biological replicates). Closed-loop control not only reduced the error on average, but also made the responses more reliable. To show this, we decomposed the MSE into a squared bias, which measures the average deviation from the target, and a variability term, which measures how much individual trials differ from each other. Inter-trial variability under closed-loop control was 19% of the open-loop value (ratio 0.19; lower in 3/3 mice; *n* = 3 mice). These results demonstrate that closed-loop control yields more accurate and more reliable trajectory steering than open-loop stimulation.

We next extended closed-loop control to multidimensional, time-varying targets, in which several areas are controlled at the same time by several inputs (multi-input multi-output, MIMO, control). We used the gains identified in the SISO experiments, but halved them, since interactions between areas can reduce the stability of the closed loop when several areas are controlled together (Supplementary Information, Appendix 2). As a first example, we controlled the activity of the left and right primary motor cortex (M1) together, with a target trajectory describing a circle in the two-dimensional space of their activity (Fig. 4g). In an example mouse, the activity followed one full cycle of the circular target trajectory, both clockwise and counterclockwise, again with lower MSE and inter-trial variability than open-loop control (Fig. 4h; *P* = 8.5 ×10^*−*6^ and 1.2 × 10^*−*5^ for MSE, and *P* = 8.5 × 10^*−*6^ and 1.5 × 10^*−*4^ for variability, for clockwise and counterclockwise runs, respectively).

Finally, we asked whether the same approach could control a high-dimensional, cortex-wide trajectory within the controllability manifold. To this end, we used a multidimensional PI controller, which controlled the activity of all cortical areas simultaneously (Fig. 4i-l; Extended Data Fig. 5g). Closed-loop control tracked the target trajectory with lower error and lower inter-trial variability than open-loop control (Fig. 4j,k; Extended Data Fig. 6a,b). The MSE was 33% and the inter-trial variability 30% of the open-loop values (geometric-mean closed÷open ratios 0.33 and 0.30; lower under closed loop in 3/3 mice; per-mouse trial-level *P* = 6.6 × 10^*−*6^, 7.5 × 10^*−*6^ and 9.8 × 10^*−*3^ for MSE, and *P* = 1.9 × 10^*−*5^, 1.5 × 10^*−*4^ and 8.4 × 10^*−*4^ for variability; *n* = 3 mice, biological replicates). In conclusion, these results show that closed-loop control can steer cortex-wide activity along high-dimensional trajectories in real time, with higher precision and lower variability than open-loop control.

## 3 Discussion

In this study, we developed a framework to describe and control cortex-wide neural dynamics. We built and experimentally validated a linear causal model based on the cortex-wide perturbome, a causal map of cortico-cortical interactions, which differed from correlation-based functional connectivity. Using optimal control theory, we derived from this model the cortical controllability manifold, and confirmed experimentally that cortical activity can be driven much more effectively along trajectories within the controllability manifold than outside it. Finally, we used high-dimensional closed-loop control to accurately steer cortex-wide activity along desired multidimensional trajectories in real time. To our knowledge, this is the first demonstration of closed-loop control of high-dimensional neural population activity.

Our results are broadly relevant for how large-scale brain dynamics are studied. Cortex-wide dynamics have been characterised almost entirely with observational, correlational measures. Perturbational approaches exist, for instance combining transcranial magnetic stimulation with EEG [47, 48], or optogenetics with fMRI [49], but the stimulation is typically applied at a single site, without control over its spatiotemporal pattern. Control-theoretic studies have described brain networks in causal terms, for instance by estimating their controllability Gramian [35], but these estimates were derived from structural or observational data, and have not been tested against direct perturbations at the scale of the whole cortex. By estimating controllability from perturbational responses and validating its predictions through targeted stimulation, our approach bridges the gap between describing cortical dynamics and actively steering them.

The comparison of the perturbome with functional connectivity revealed a clear difference between the two. Functional connectivity was spatially widespread and bilateral, whereas causal connectivity was spatially localised and largely confined to one hemisphere, consistent with recent perturbational studies [42, 49, 50]. A possible explanation is that the two measures reflect different sources of interaction: functional connectivity may be dominated by shared input, for instance from subcortical structures, which drives both hemispheres together, whereas the perturbome mainly reflects direct cortico-cortical interactions [51, 52]. Note that this overall difference does not exclude shared structure between the two, and specific directed motifs may be common to observational and perturbational maps, as recently reported [50, 53].

Our results on cortical controllability are relevant for any experimental or therapeutic paradigm that aims to write activity into the brain. The controllability Gramian partitions state space into readily reachable population states and those requiring prohibitively large inputs. This information is needed for the design of closed-loop neuromodulation and of brain–computer interfaces that deliver feedback to the brain, yet the Gramian has rarely been characterised experimentally [36].

Notably, closed-loop control also reduced trial-to-trial variability five-fold, showing its potential as a general strategy for optogenetic causal experiments, as it allows an experimenter to directly control the neural effect of stimulation rather than applying a fixed stimulus.

Our study suggests several directions for future work. First, while our chosen scale of mesoscale activity offers a good compromise between coverage of the whole cortex and the precision of imaging and stimulation, this framework can be extended to cellular resolution, using two-photon all-optical interrogation of neuronal ensembles [54, 55], or potentially to the human brain, by combining EEG or fMRI readout with targeted stimulation such as transcranial magnetic stimulation or focused ultrasound [47, 56]. Closed-loop stimulation is already being explored for the treatment of brain disorders, for instance in Parkinson’s disease [57, 58], and high-dimensional control may extend these approaches from regulating single signals to steering the dynamics of entire networks. Second, deviations from linearity will be important to characterise using expanded stimulus sets. Finally, while bidirectional optogenetic control combined with simultaneous imaging is not possible with current tools, directly comparing excitation-based approaches [59] with the current inhibition-based approach will allow further refinement of the model.

In summary, our results move the study of high-dimensional neural dynamics beyond observation and into the realm of causal manipulation. Beyond describing the trajectories neural activity follows, it is now possible to identify which are reachable and to steer activity along them in real time. High-dimensional closed-loop control thus offers both a tool and a framework for probing neural dynamics and their causal role in neural computation and behaviour.

## 4 Methods

### 4.1 Animals

All animal procedures were carried out in accordance with institutional guidelines and under a project licence issued by the UK Home Office, in compliance with the Animals (Scientific Procedures) Act 1986. Mice were housed on a 12 h light–dark cycle, and all experiments were performed during the light phase. For simultaneous optogenetic inhibition and calcium imaging we used triple-transgenic mice expressing the calcium indicator GCaMP6s in excitatory (CaMKII*α*^+^) neurons and Cre recombinase in parvalbumin-positive (PV^+^) interneurons. These were generated by crossing tetO-GCaMP6s (JAX 024742) with CaMKII*α*-tTA (JAX 007004) mice and crossing the offspring with homozygous PV-Cre mice; all lines were maintained on a C57BL/6J background. Both male and female mice were used.

Opsin-negative littermates served as controls, isolating opsin-mediated effects from non-specific responses to the stimulation light (see *Statistical modelling*). Cortex-wide mappings and model identification were performed in six opsin-expressing and six opsin-negative mice, the on/off manifold experiment in four, and the closed-loop control experiments in three.

### 4.2 Surgery

Cortex-wide expression of the red-shifted excitatory opsin ChrimsonR was achieved by intravenous viral transfection. A Cre-dependent construct (ssAAV-PHP.eB/2-hSyn1-dlox-ChrimsonR-tdTomato-dlox-WPRE-bGHp(A); ETH Zurich Viral Vector Core) was delivered by tail-vein injection (3×10^11^ viral genomes in 100 *µ*l saline), restricting functional opsin to PV^+^ interneurons, and at least four weeks were allowed for expression before imaging [60]. For head-plate implantation, mice were anaesthetised with isoflurane (4% induction, 1–1.5% maintenance) and placed in a stereotaxic frame. Pre-surgical medication comprised meloxicam (5 mg kg^*−*1^, analgesia), dexamethasone (3.8 mg kg^*−*1^, anti-inflammatory) and atropine (0.08 mg kg^*−*1^), and core temperature was held at 35 °C. After removal of the skin over the dorsal skull, a head-plate was affixed with transparent dental cement (Super-Bond C&B) and the exposed skull was coated with thin layers of cyanoacrylate to produce a clear optical window through the intact skull [61, 62]. Post-operative antibiotic (Betamox, 120 mg kg^*−*1^) and analgesia (methadone, 10 mg kg^*−*1^; meloxicam for ≥2 days) were administered, and mice recovered for at least one week before experiments.

### 4.3 Widefield calcium imaging

Cortex-wide activity was imaged through the intact cleared skull of awake, head-fixed mice on a custom inverted tandem-lens macroscope (Cosys, UK) built from two photographic objectives mounted face to face (Nikon AF-S 85 mm f/1.8G and AF 50 mm f/1.4D), giving a resolution of ≈20 *µ*m per pixel. The cortex was illuminated with interleaved collimated blue (470 nm; Thorlabs M470L4) and violet (405 nm; Thorlabs M405L4) light at ≈0.03 mW mm^*−*2^, combined through a dichroic mirror (Chroma 51008): the blue channel reports calcium-dependent fluorescence and the violet channel provides a haemodynamic reference used for correction (see *Closed-loop* Δ*F/F extraction and haemodynamic correction*). Images were acquired with a global-shutter CMOS camera (Point Grey Grasshopper3) at 56 Hz and binned 2 × 2 on the fly, giving ≈28 Hz per channel (calcium-frame interval *dt* = 0.036 s); illumination and camera exposure were synchronised by a microcontroller (Teensy 3.2). Data were downsampled to 300 × 304 pixels for analysis.

### 4.4 Stimulation setup

Patterned optogenetic input was delivered with a DLP light projector (Optoma XGA 400) integrated into the microscope (Cosys, UK). Projected light was focused through an achromatic doublet and passed through a red band-pass filter (Chroma ET632/60m) to give 600–660 nm excitation at ≈0.5 mW mm^*−*2^, and patterns were generated in PsychoPy with custom Python code. Because ChrimsonR is red-shifted, activating PV^+^ interneurons suppresses local cortical activity [63, 64], so red-light patterns produced spatially targeted optogenetic inhibition. The red actuation light lies outside the green GCaMP emission band, so the projector output is not detected on the calcium-imaging channel and imaging and perturbation proceed simultaneously without optical crosstalk. Projector pixels were mapped to camera and cortical coordinates by imaging a calibration grid and fitting an affine transform, which was used to warp stimulation ROIs onto the atlas. For closed-loop control, commands were delivered within a calibrated linear range of normalised projector intensities, into which all feedforward and feedback signals were mapped (see *Feedback controller*).

### 4.5 Preprocessing of widefield data

Offline analysis of the mapping sessions followed an established widefield pipeline [12, 65]. Each session’s video was first motion-corrected by rigidly aligning every frame to a time-averaged reference, maximising the enhanced correlation coefficient, and then downsampled by 2 × 2 spatial averaging. Per-pixel Δ*F/F* was computed using the session-mean fluorescence as baseline *F* ; in optogenetic sessions, stimulation trials were excluded from the baseline estimate. The concatenated blue and violet videos were denoised and compressed by singular-value decomposition, retaining the top 500 components. Temporal traces were high-pass filtered (second-order Butterworth, 0.0033 Hz), with an additional 7 Hz low-pass applied to the violet trace. Haemodynamic artefacts were then removed for each pixel by subtracting a scaled violet trace from the blue trace, the scale being obtained by regressing the violet trace onto the blue trace. The atlas registration (below) and this per-pixel haemodynamic correction were applied equivalently on-line, frame by frame, during closed-loop control (see *Closed-loop* Δ*F/F extraction and haemodynamic correction*).

### 4.6 Retinotopic mapping and atlas registration

Sessions were registered to the Allen Common Coordinate Framework in two steps. Within a mouse, sessions were aligned by manual rigid registration of the cortical vasculature; across mice, brains were aligned to the atlas by rigid registration to anatomical landmarks – the sagittal suture, the olfactory-bulb/anterior-cortex boundary and the medial posterior base of the retrosplenial cortex. Registration was verified by retinotopic mapping, confirming that higher visual areas fell at their expected atlas locations [66–68]. For retinotopy, an inverting-checkerboard bar was swept across the visual field of each eye (10 sweeps per cardinal direction; bar 20° wide, checks inverting at 6 Hz), with spherical correction for the planar monitor. Stimulus-aligned Δ*F* movies were Fourier-decomposed at the sweep frequency to obtain phase and magnitude maps; the visual field sign was computed as the sine of the angle between the local horizontal and vertical phase gradients, smoothed (Gaussian, *σ* = 3 px) and thresholded at 1.5 SD.

### 4.7 Cortical parcellations

Three parcellations were derived from the same retinotopy-verified Allen registration (see *Retinotopic mapping and atlas registration*). The first is the Allen atlas itself.

Because Allen areas are heterogeneous in size, we derived from it a second, experiment-specific parcellation. Anatomically adjacent areas belonging to the same functional division were merged into single macro-areas: somatosensory cortex (S), barrel cortex (BC), posterior parietal cortex (PPC), posteromedial visual cortex (PM) and retrosplenial cortex (RSC). Conversely, secondary motor cortex was too large to be treated as a single unit and was subdivided into three: anterolateral motor (ALM), medial motor (MM) and posterior motor (MP). Primary visual (V1) and primary motor (M1) cortex were retained as defined in the Allen atlas. This parcellation, in a fixed canonical order, defines the state vector *x* used throughout (perturbome, linear model, controllability and control).

The third parcellation is a fine grid, used for spatially detailed stimulation independent of anatomical boundaries. The cortical surface was tiled with squares of equal area, each 1*/*106 of the imaged cortex (53 per hemisphere, 106 in total; ≈700*µ*m side length), spanning the whole dorsal cortex. Grid squares disregard ROI borders by design.

### 4.8 Stimulation protocols

Stimulation site and condition were randomised within a session, and each condition was repeated for a fixed number of trials. Unless stated otherwise, light was delivered at full power.

#### Duration series

Square steps of 0.1, 0.2, 0.5 and 1.0 s were delivered to single areas, randomised across both duration and area, with a 2 s inter-stimulus interval and 20 trials per condition.

#### Amplitude series

As above, at fixed 1.0 s duration, with intensity varied over five levels spanning 37.5–50–62.5–75–87.5% of full power; the 1.0 s pulse of the duration series provides the 100% level. 20 trials per condition.

#### Paired stimulation

The 20 parcels were split into a posterior set (BC, PPC, PM, V1 and RSC, in both hemispheres) and an anterior set (M1, S, ALM, MM and MP, in both hemispheres). Within each set, every pair of parcels was stimulated simultaneously 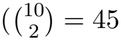 pairs per set, 90 in total), including same-hemisphere, cross-hemisphere and homotopic pairs; no pair spanned the two sets. Each pair received 1.0 s pulses, 15 trials per pair.

#### Periodic stimulation

Square waves (50% duty cycle) at 1, 2.5 and 5 Hz were delivered for 10 s per trial with a 20 s inter-trial interval, 10 trials per condition.

#### Grid stimulation

Each grid square was stimulated with 1.0 s steps, 20 trials per square, with the timing of the duration series.

#### Open-loop manifold test

Spatiotemporal patterns, in which the input to every area was updated at every frame, were computed to drive the cortex along target trajectories lying either inside or outside the controllability manifold (see *Cortical controllability theory*). Trials lasted 4 s with a 15 s inter-trial interval, 20 trials per condition, interleaved.

Every protocol was run in both opsin-expressing and opsin-negative mice, so that opsin-specific effects could be isolated by contrast (see *Statistical modelling*).

### 4.9 Extraction of responses

For the perturbome, per-trial responses were extracted from the preprocessed, registered sessions. For each stimulation condition, activity was aligned to stimulus onset, the pre-stimulus baseline was subtracted, and trials were averaged to give a mean spatiotemporal response per condition, retaining single-trial data for statistics. Mapping was performed across two sessions per mouse (anterior areas in one, posterior in another); a mouse’s conditions were pooled across its sessions by identity.

Responses were stored per condition as single-trial ROI tensors (trials × ROIs × time) together with trial-mean pixel maps.

### 4.10 Computation of the perturbome

The perturbome is the matrix *M* whose entry *M*_*ij*_ is the effect at area *j* of stimulating area *i*. For each stimulation condition the response of every area was summarised by a scalar measure of evoked Δ*F/F*. For stimulations shorter than 1s, the measure is the mean over the whole stimulation window. Because a long stimulus has a transient onset before settling to a regime level, for 1s long stimuli it was the mean over the settled tail (the last 15% of the window). Entries are opsin-specific effects, that is, the contrast between opsin-expressing and opsin-negative mice for the same condition, so that non-opsin-driven responses to the stimulation light do not enter the matrix (See Statistics).

### 4.11 Frequency-domain analysis and frequency-resolved perturbomes

Responses to periodic stimulation were analysed in the frequency domain. For each condition and each trial, the complex Fourier coefficient of every area’s timeseries was computed at the stimulation frequency,

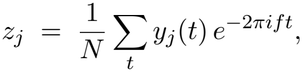

the scaling chosen so that |*z*_*j*_| is the amplitude of the driven sinusoid in Δ*F/F*. The analysis window discarded the first half of the stimulation period as transient and spanned an integer number of cycles, so that the drive frequency falls exactly on a Fourier bin. Trials were combined by averaging the complex coefficients: the vector mean |*⟨z*_*j*_*⟩*| is the coherent (evoked) amplitude, retaining only activity phase-locked to the drive. At the drive frequency we call it the entrained amplitude.

Phases were referenced to the stimulated area, 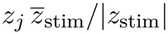 , so that the stimulated area had zero phase.

Frequency-resolved perturbomes were then assembled exactly as the pulse perturbome, with the entrained amplitude at the driven frequency as the response measure: entry *M*_*ij*_ is the entrained amplitude of area *j* when area *i* was driven, one matrix per stimulation frequency, in the same fixed canonical area order. Entrained amplitude is expressed as a percentage of baseline fluorescence.

### 4.12 Far-red emission experiments

To ensure that the perturbational effect from ROI to ROI is mediated by neural connectivity and not light scattering, we also performed experiments in which we replaced the GCaMP (green) emission filter with a far-red filter, in perfused mice, and we infused the cortex with a red-excitable, far-red dye, so that the delivered red stimulation light drove a far-red emission that could be imaged directly.

### 4.13 Linear model

We modelled cortex-wide perturbational dynamics as a linear time-invariant system, *x*(*t* + 1) = *Ax*(*t*) + *Bu*(*t*), where *x*(*t*) is the vector of ROI activities, *u*(*t*) the per-area optogenetic input. The matrix *A* describes the recurrent dynamics of the ROIs. The matrix *B* describes how the stimulation of each area affects the activity of the network, mediated by the connectivity.

*A* and *B* were fitted by ridge regression on one-step-ahead prediction from the artifact-corrected single light pulse responses, in discrete time, *x*[*k* + 1] = *Ax*[*k*] + *Bu*[*k*]. We started by fitting the full *A* and *B* matrices. The off-diagonal elements of *A* were smaller compared to the diagonal ones. This is expected, given that recurrent oscillations at the calcium timescale are smaller compared with the perturbational connectivity effect which is absorbed by *B*. Thus, in order to have a better conditioned fit and less prone to overfitting, we constrained *A* to be diagonal and *B* to be full. The ridge penalty was selected by cross-validation over held-out trials, and models were scored by the *R*^2^ of free-run simulation of the entire response from the initial state and the input alone. The cross-validation split was chosen such that 50 per cent trials per mouse were pooled to train the model, and the other 50 per cent to test it. Model was both trained and tested on mean responses. This is because our goal is to model the perturbome rather than the full trial-by-trial dynamics of cortex.

After single-mouse cross validation, predictive accuracy was also quantified by validation on other mice (train on one, test on the other, performed for all the 30 ordered mouse pairs). Also, as a test of linear input superposition, it was tested by predicting responses to simultaneous two-area perturbations from the single-area fit.

For all the above fitting, the non-opsin specific effects were removed from every mean response. The shape of that artifact, per stimulation and per area, was estimated as the trial-averaged response of the opsin-negative controls to the same condition, giving an artifact template. Its magnitude varies between mice and stimulations, and was estimated for each stimulation from the contralateral primary visual cortex, which carries the artifact but essentially no local optogenetic effect. That is, a single scalar *β* was fitted by least squares without intercept, from stimulus onset,

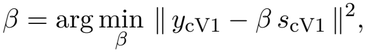

where *y*_cV1_ is the measured contralateral-V1 time course and *s*_cV1_ the template in that same channel. The scaled template was then subtracted from every area, *y*_corrected_ = *y* − *βs*. Removal was inspected per stimulation and per area before fitting.

### 4.14 Functional connectivity

Functional connectivity was computed from spontaneous sessions, in which mice were head-fixed and unstimulated. ROI timeseries were extracted from the registered, haemodynamic-corrected data using the same parcellation and as the perturbome, so that the two matrices are directly comparable. Two measures were computed: the Pearson correlation between ROI timeseries, and the Pearson correlation after global signal regression.

### 4.15 Cortical controllability theory

We developed a framework to control the cortical model using the optogenetic inputs. Please see Appendix 1 for full details.

In brief, to compute optogenetic inputs required to drive the cortex along a desired trajectory, we formulated a quadratic optimisation problem.

Because the model is linear, the stacked achieved trajectory over a fixed time horizon is a linear function of the stacked input, *X* = **B** *U* , where **B** is the compound input–response (controllability) operator [69, 70]. To reach a target trajectory *X*_des_ we solved

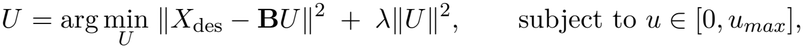

with MATLAB’s `quadprog`. The term *λ∥U ∥*^2^ penalises input energy and the box constraint enforces the projector’s power range, where *u*_*max*_ is maximum power. Reachability was characterised by the controllability Gramian *W*_*c*_:

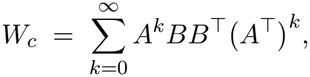

and we defined the most-controllable manifold as the subspace spanned by its leading eigenvectors. That was the smallest set of modes whose cumulative eigenvalue mass reaches 97.5%. Targets planned within this manifold are reached accurately and at low input energy, whereas targets along weakly controllable directions require large inputs.

### 4.16 Target trajectories and optimal inputs in the controllability manifold

Target trajectories were constructed as ellipsoids in state space: the leading Gramian eigenvectors were modulated by cosine functions with a fixed relative phase lag, tracing a closed elliptical trajectory within the most-controllable manifold spanned by the leading 3 eigenvectors of the Gramian. An analogous ellipsoid was constructed in the non-controllable manifold (first 3 eigenvectors after the 97.5% threshold) as an unreachable comparison for the open-loop inside- versus outside-manifold experiment. Both trajectories, inside and outside the most controllable manifold, share a common DC inhibitory offset, so that all the single-ROI trajectories are negative (inhibitory). Optimal inputs to achieve both trajectories (on and off manifold) were normalised such that they had the same energy.

### 4.17 Simulations

Model predictions were simulated in MATLAB by iterating the identified system, *x*[*k* + 1] = *Ax*[*k*] + *Bu*[*k*], from rest under the optimal input computed for each target trajectory (see *Cortical controllability theory*). For the inside- versus outside-manifold comparison, simulated and measured trajectories were projected onto the leading Gramian eigenvectors (Gramian Component Analysis, see [36]). Inputs for the two conditions were energy-matched, so that their ratio of output energy is the quantity the Gramian predicts.

Closed-loop behaviour was simulated in the same framework by applying the feedback law to the identified model and characterised with standard control-theoretic analyses of the loop transfer function (step responses, gain and phase margins - for details see Appendix 2).

### 4.18 Real-time Δ*F/F* extraction, haemodynamic correction and stimulation

We developed a software that performed image acquisition, Δ*F/F* , haemodynamic correction, ROI extraction, control update and pattern delivery all within a single camera frame, so that the perturbation delivered on frame *k* + 1 is computed from the neural state measured on frame *k*.

This was achieved with a multithreaded architecture. An acquisition thread services the camera without interruption: for each blue frame it computes Δ*F/F* = (*F* − *F*_0_)*/F*_0_ against a per-pixel baseline, for each violet frame the corresponding violet Δ*F/F* , and removes haemodynamic contamination by subtracting the violet image scaled by pre-computed per-pixel regression coefficients; the corrected frame is then pushed onto a first-in-first-out queue. A separate control thread consumes that queue, averages corrected Δ*F/F* within atlas-defined regions, updates the filtering and feedback law (see *Feedback controller*), and writes the new projector pattern. Decoupling the two threads ensures that camera servicing is never blocked by control computation. Queue depth was recorded on every frame as a direct measure of real-time performance, and trials in which the loop fell behind were rejected post hoc.

The per-pixel baselines (mean GCaMP fluorescence image, mean violet excited control image) and haemodynamic coefficients used online were estimated once per session, before imaging, from a 3 min calibration recording, by the same computation as the offline pipeline (see *Preprocessing of widefield data*).

### 4.19 Feedback controller

For details about the controller, see Appendix 2. Closed-loop control combined a model-based feedforward (FF) input with proportional–integral (PI) feedback. The feedforward input was computed offline from the linear model to drive the system along a desired reference trajectory (see *Cortical controllability theory*). Online, at each frame the extracted ROI signal *y* was low-pass filtered by a first-order exponential moving average (EMA),

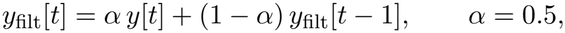

The feedback command used the standard reference-minus-output error convention,

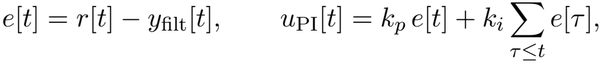

with the total command *u* = *u*_FF_ + *u*_PI_.

Because the input-to-signal gain is negative – greater optogenetic inhibitory input lowers Δ*F/F* – negative gains *k*_*p*_ *<* 0, *k*_*i*_ *<* 0 are required for negative feedback under the *r* − *y* convention. Integrator wind-up was prevented by freezing the error integral whenever the command was saturated and the error pointed further into the active bound:

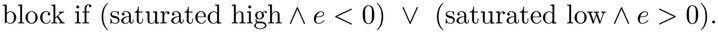

The same control law applies in the single-area and multidimensional settings: for one controlled area the error *e*[*t*] is scalar, whereas for a multidimensional target it is a vector and each input channel is updated from its corresponding error component. Closed-loop (FF+PI) trials were interleaved with open-loop (FF-only) trials sharing the identical feedforward input, so that the two conditions differ only in the feedback term.

### 4.20 Control performance measures

Control was quantified on the de-meaned trajectories (per-ROI time mean removed). *X*_*des*_ is the desired and *X* is the achieved response. Control measures are the projection gain *β* = *⟨X, X*_*des*_*⟩/∥X*_*des*_∥^2^, which is the least-squares scaling factor that best maps the desired trajectory onto the achieved one; the Pearson correlation *r* between *X* and *X*_*des*_; and the driven energy *β*^2^*∥X*_*des*_∥^2^. Finally, we computed the mean squared error (MSE) between the full, non-demeaned achieved and target trajectories. Metrics were referenced both to the desired trajectory, which measures the inside/outside contrast, and to the achievable trajectory predicted by the bounded-input model, which tests the model rather than the contrast. We computed two nulls: unstimulated inter-trial segments, and the reference circularly shifted in time, which destroys phase while preserving its spectrum.

For the closed-loop experiments, open- and closed-loop trials were compared by mean squared error and by trial-to-trial variability, using the exact decomposition MSE = bias^2^ + variability, where variability is the mean squared deviation of single trials from the condition mean.

### 4.21 Statistical modelling

#### Opsin-specific effects

The primary contrast for every mapping result is opsin-positive versus opsin-negative animals under the identical stimulation protocol, so that heat, haemodynamic and visual responses to the stimulation light do not enter the perturbome. It was tested with a linear mixed model on single-trial data, value *∼* group + (1 ∥ mouse), fitted by restricted maximum likelihood (`statsmodels` [71]), with group as a fixed effect and a per-mouse random intercept. Values different from zero are only the significant ones after Benjamini-Hochberg correction. We accompanied every contrast with mouse-level robustness tests (one value per mouse): two-sided Welch *t*-test, two-sided Mann–Whitney *U* test and Hedges’ *g* (small-sample corrected) [72]. *Paired within-mouse comparisons*. Comparisons of two quantities measured in the same animals use the two-sided Wilcoxon signed-rank test. At *n* = 6 its smallest attainable value is *P* = 0.031, so per-mouse consistency (*k/*6 animals) is reported alongside every such *P*. The two cross-hemisphere features were additionally tested by an exhaustive sign-flip permutation over all 2^6^ = 64 sign assignments of the per-mouse paired differences, which is exact and has the same floor.

When comparing the perturbome with functional connectivity, in order to avoid that thresholding inflates significance, matrices are compared unthresholded.

#### Permutation inference for matrices and subspaces

Cells of a connectivity matrix are not independent, so matrix-level comparisons are tested by permuting ROI labels rather than cells, applied jointly to rows and columns (Mantel-type test [73]).

Comparisons between two objects measured in the same animal use one shared label permutation; comparisons across animals permute labels independently within each mouse, because a shared permutation leaves a cross-mouse correlation invariant and yields a degenerate null. All Monte-Carlo permutation *P* values are computed as (1+*k*)*/*(1+*n*_perm_) and are therefore bounded below by the number of shuffles: *n*_perm_ = 10^4^ for the perturbome-versus-connectivity Mantel tests, the directional-component test and the Gramian eigenvector-consistency tests; 5,000 for the Gramian-versus-connectivity subspace alignment; and 1,000 for the model frequency-response Mantel test. Eigenvectors are compared as ∥ cos ∥ alignments, which removes the sign ambiguity; near-degenerate modes are not compared individually but as a subspace, by principal angles. *Multiple comparisons*. Correction is by the Benjamini–Hochberg false-discovery-rate procedure [74], and the family is the set of tests actually read together. For the pulse and frequency perturbomes it is the 20 responding regions within each stimulated area, separately for each response measure and each stimulation frequency. When assembling the perturbome we recomputed a false-discovery rate across the whole 400-cell matrix, which is the stricter correction for reading the matrix as a single object. *Exclusion criteria*. Closed-loop and open-loop driving trials were rejected when the real-time loop fell behind, by a fixed rule applied before any analysis: a frame counts as overloaded when the acquisition queue exceeds a depth of three, and a trial is discarded when more than 10% of its frames are overloaded. The first 30 frames of every driving trial, which contain the designed onset ramp rather than the target trajectory, are excluded from all tracking metrics, identically in the open- and closed-loop conditions. One opsin-negative mouse lacks its posterior 2.5 Hz recording, so ten conditions at that frequency have five rather than six control mice; this is missing data rather than an exclusion, and the mixed model accommodates the unbalanced design. No exclusion was applied at the level of mice, and no outlier rule was applied to the mapping data. All analyses were performed in Python 3 (`numpy, scipy` [72], `statsmodels` [71]) and MATLAB (`fitlme, signrank`).

## Data and code availability

Analysis and acquisition code will be released publicly upon publication. The system is implemented in Python 3 (real-time acquisition, closed-loop control, Δ*F/F* and haemodynamic correction, response extraction and group analysis), MATLAB r2022a (controllability, optimal input computation and simulation) and C, running on the Arduino microcontroller that synchronises illumination, camera exposure and stimulus timing; visual and optogenetic stimuli were generated in PsychoPy. The data supporting the findings of this study will be available after publication.

## Acknowledgements

We thank Dimitar Kostadinov, Gianmaria de Tommasi, Elizabeth de Laittre, Marco Ferretti, Nicolas Skatchkovsky and Andrew Yuan for helpful conversations and comments on the manuscript. This work was supported by the Wellcome Trust (AK, 206222/Z/17/Z, 227340/Z/23/Z; SS, 225412/Z/22/Z), and the London Interdisciplinary Biosciences Consortium LIDo (GdA, FMF)

## Author contributions

GdA, SS and AGK designed the experiments. GdA optimised the closed loop all-optical setup, developed the model, performed the experiments and analyzed the data. MH built the setup for all-optical widefield imaging and stimulation with closed-loop capability, and performed surgeries and viral injections. FMF performed surgeries and viral injections. MD contributed to data acquisition. SYT provided technical support and contributed to light scattering control experiments. AGK and SS provided supervision. PE and FET provided additional supervision. GdA, SS and AGK wrote the manuscript. All authors contributed to discussions on the manuscript.

---

**Figure S1:**
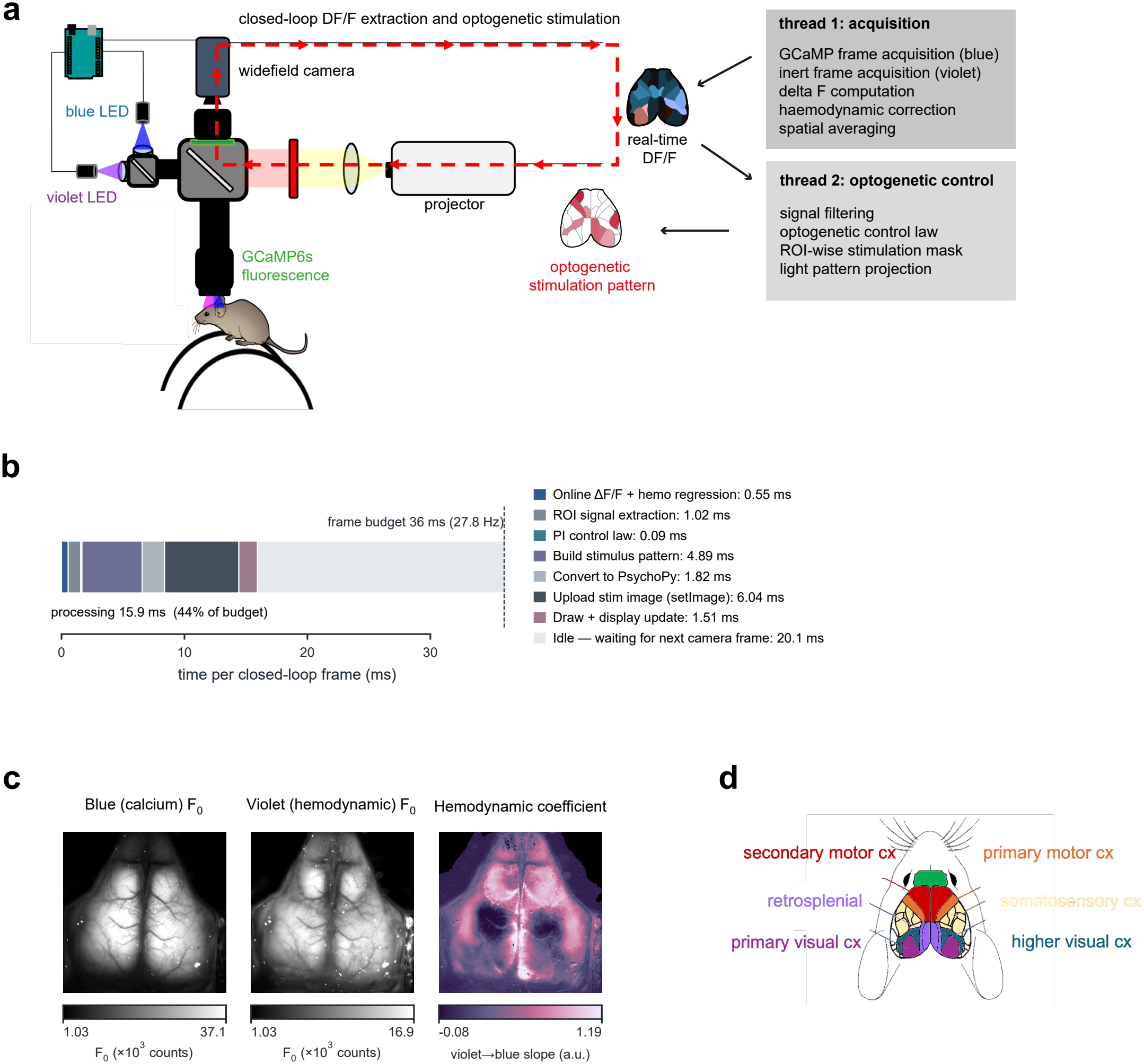
The real-time closed-loop system. **a** A schematic of the closed-loop widefield all-optical system. The system captures the GCaMP fluorescence image (blue light excitation) and an inert image (violet light), then a multithreaded code computes real-time ΔF/F, haemodynamic regression, processing, control law, and delivers patterned light. All is repeated in loop at 27.8 Hz. **b** Median per-frame processing budget of the real-time loop: one closed-loop frame (36 ms, 27.8 Hz) decomposed into the clock cost of each stage (single bar). Processing totals 15.9 ms (44% of the frame), of which online Δ*F/F* with hemodynamic regression is 0.55 ms and the PI control law 0.09 ms; the rest is stimulus generation and display. Grey, camera-limited idle to the frame-budget line (dashed). **c** The three per-pixel maps used for online Δ*F/F* (one example session, its own imaging space). Left and middle, blue (calcium) and violet (hemodynamic) baselines *F*_0_; right, the pixelwise violet→blue regression coefficient subtracted before Δ*F/F*. **d** Schematic dorsal view of the cortex accessible to widefield imaging, with the main areas named, left and right hemispheres.

**Figure S2:**
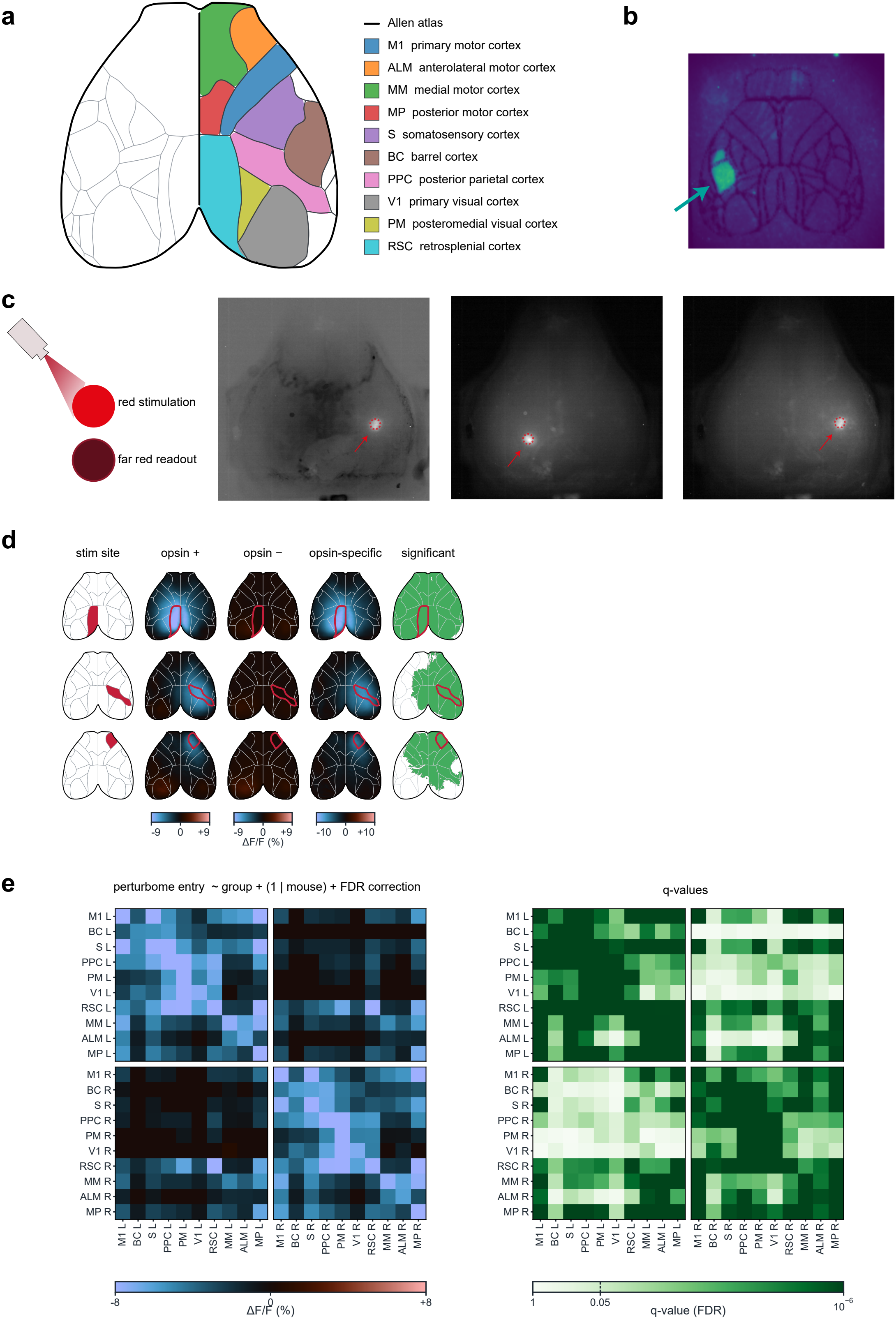
The functional cortical atlas, precision of stimuli delivery, statistical model. **a**, Dorsal view of the imaged cortex. The midline separates the fine Allen reference parcellation (left, grey) from our working atlas of ten macro-areas (right, colour). **b**, Validation of light delivery on a printed cortical atlas. The stimulation pattern targeting the two ROIs comprising our macro-area of left barrel cortex (BC) was projected onto a paper replica of the atlas and imaged. **c**, Validation of light delivery on cortical tissue. In a perfused mouse the GCaMP (green) emission filter was replaced with a far-red filter, and the cortex was infused with a red-excitable, far-red dye, so that the delivered red stimulation light drives a far-red emission that can be imaged directly. The emission again localises to the targeted area, confirming precise light delivery on a real brain and not only on the paper phantom. **d**, Separation of opsin-specific effects from light artifacts. View of the same 1 s stimulation effect (opsin+ mice, *n* = 6, vs opsin− mice, *n* = 6), for three example stimulated areas (rows: RSC left, PPC right, ALM right). Columns: the stimulated area (red); the opsin+ and opsin− group-mean effect maps (shared scale); the opsin-specific effect (opsin+ minus opsin−, separate scale); and the pixels forming a significant spatial cluster (green; 2-D cluster-permutation test, 2000 label shuffles). Each single-area stimulation drives one cortex-wide suppressive cluster. **e**, Statistical model used to assess each perturbome entry, opsin versus control: perturbome entry *∼* group + (1 ∥ mouse), with FDR correction across entries. We show here the result expanded, with the q-values on the side.

**Figure S3:**
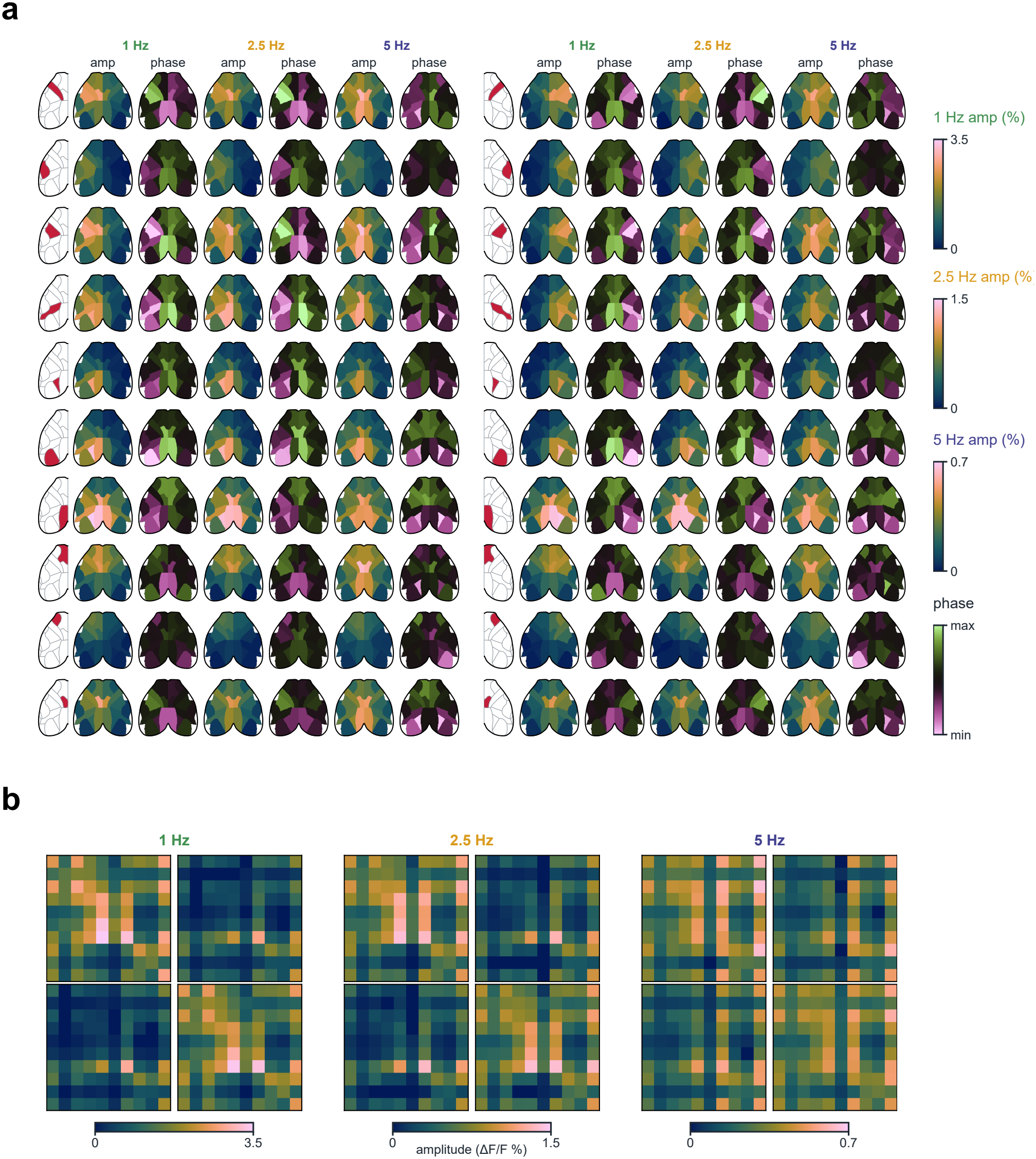
Entrained cortical response across drive frequencies. **a**, For every stimulated area (rows) at 1, 2.5 and 5 Hz, the entrained response amplitude and phase maps (*n* = 6 opsin+ mice; see Methods for the phase computation). Amplitude colour scale is per-frequency. **b**, Frequency-domain perturbome: the entrained-amplitude matrix at 1, 2.5 and 5 Hz (rows = stimulated area, columns = responding area; non-significant cells zeroed; same measure and palette as the main-figure perturbome).

**Figure S4:**
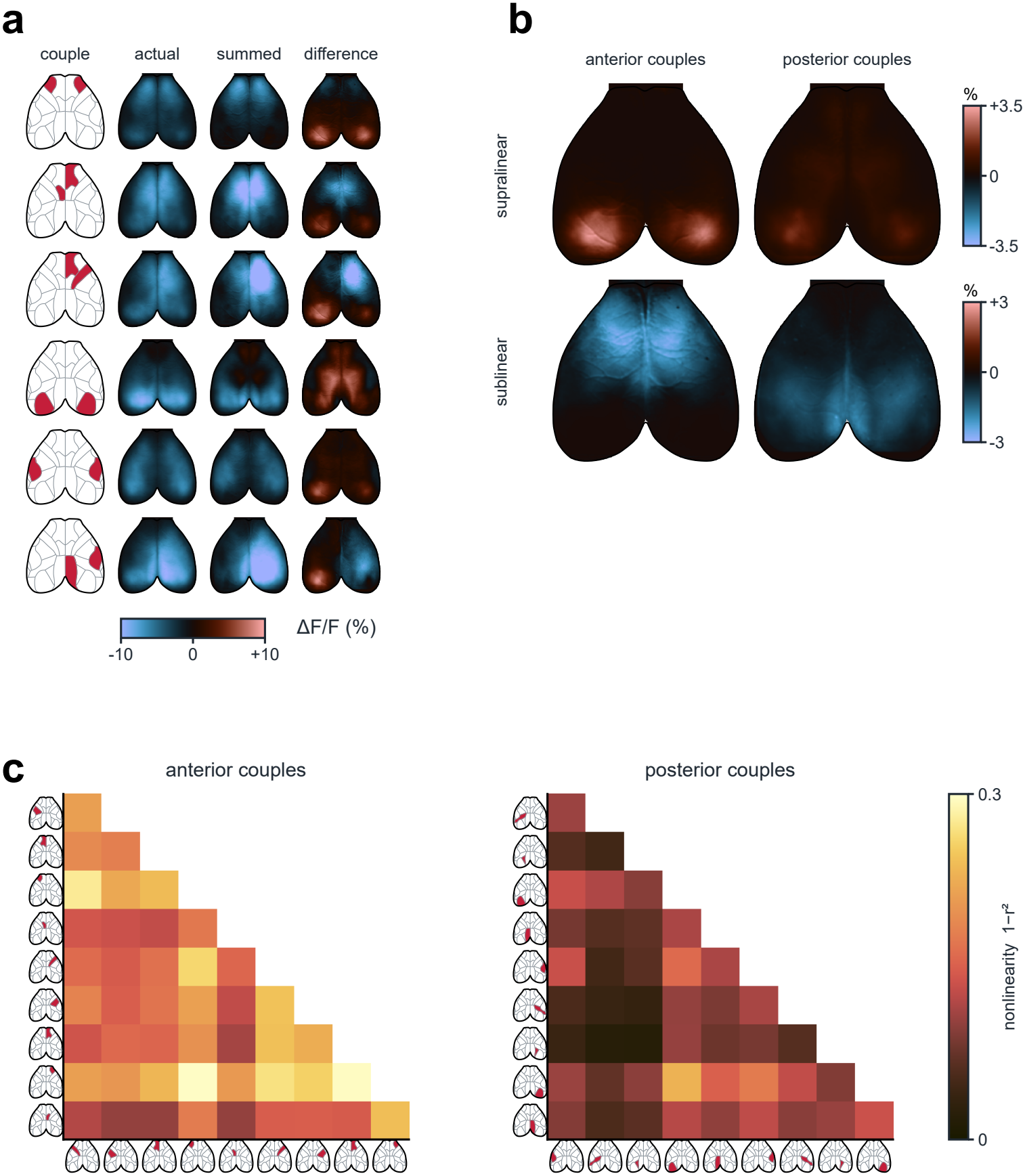
Nonlinearity exploration. Paired-area stimulation (couples; 1 s pulse, *n* = 6 opsin+ mice; the anterior session couples the 10 anterior areas pairwise, the posterior session the 10 posterior areas, 45 + 45 couples). **a**, Some example couples with visible nonlinear effects: full-brain icon (both stimulated areas red), measured response, the sum of the two single-area maps, and their difference summed−actual. **b**, Mean difference maps across all couples stimulations, anterior/posterior couples (columns) × supralinear/sublinear effects (rows). **c**, Nonlinearity matrices for anterior (left) and posterior (right) couples: each cell is 1 − *r*^2^ (*r* = spatial linearity of that couple). Tick labels are stimulation-area icons.

**Figure S5:**
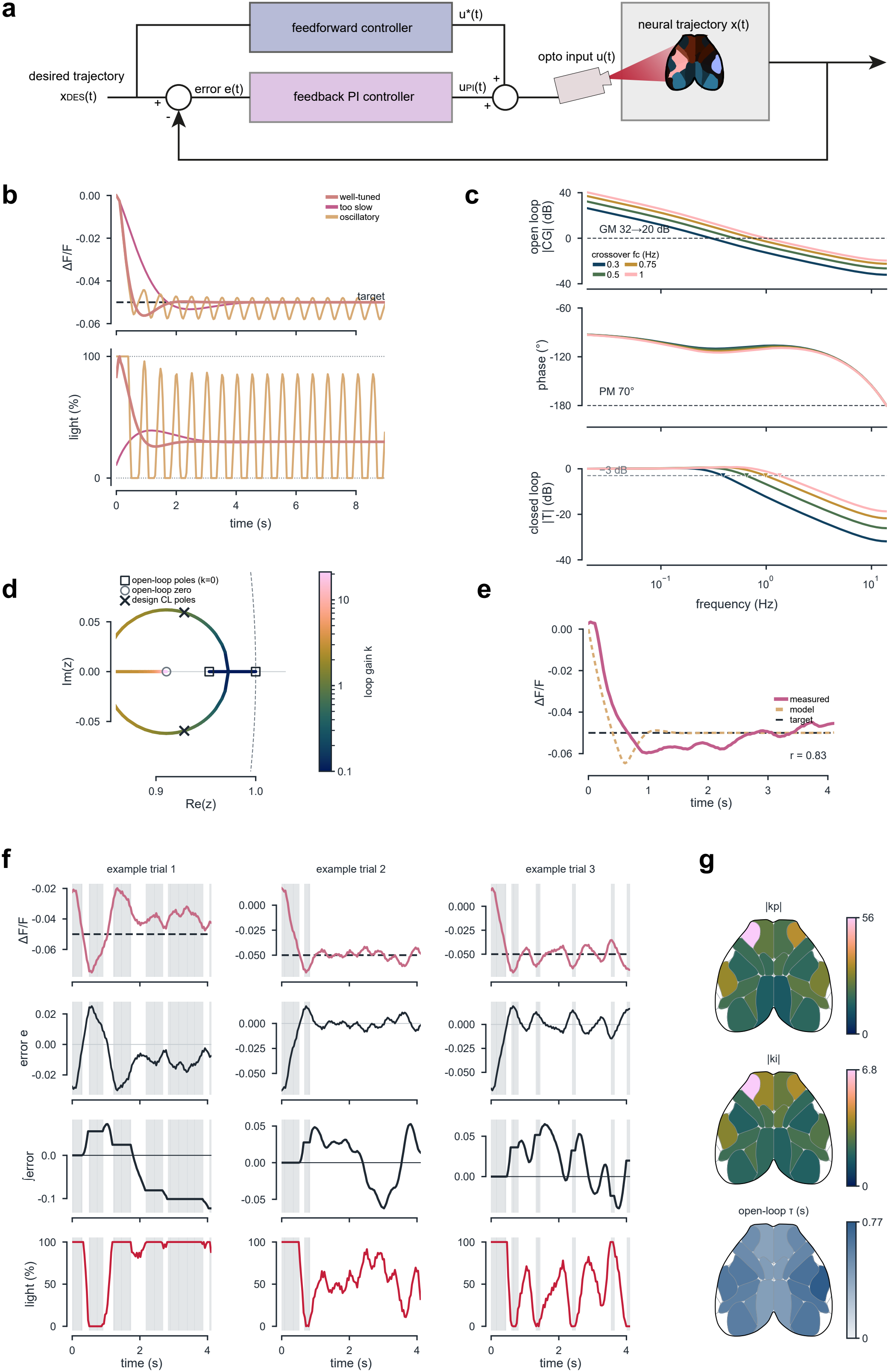
Engineering of the closed-loop controller. Per-area proportional–integral (PI) feedback control of meso-scale cortical activity. **a**, Control loop: the desired trajectory *x*_DES_ is compared with the neural trajectory *x* to form the error *e* = *r* − *x*; *e* drives the feedback (PI) controller to *u*_PI_, which is added to the feedforward term *u* (its own block) to give the projector command *u*; *u* perturbs the brain (plant), whose trajectory *x* is read out as Δ*F/F* and low-pass filtered (Exponential Moving Average filter, *α* = 0.5) to close the loop. Sign convention *e* = *r* − *x*. **b**, Getting the PI gain right matters: run a simulated brain ROI, loop gain sets three behaviours — too slow (reaches the target but ≈ 3× slower, 90% settling ≈ 1.4 s vs ≈ 0.5 s tuned), well-tuned (settles cleanly, input at an interior value), and over-tuned (≈ ×7, a bounded *∼* 2 Hz limit cycle). **c**, The gains were therefore chosen by loop-shaping: open-loop *∥CG∥*/phase and closed-loop *∥T ∥* for four crossover frequencies (0.30*/*0.50*/*0.75*/*1.0 Hz, all at PM = 70°) — gain margin 32 → 20 dB, closed-loop −3 dB bandwidth 0.39*/*0.65*/*0.99*/*1.34 Hz, resonant peak ≤ 0.8 dB. These four controllers are the ones tested in vivo (main Fig. 4b–c). **d**, Example root locus (z-plane, 0.5 Hz; colour = loop gain *k*, log scale): behaviour of the two real open-loop poles (square,*k* = 0) as *k* rises. **e**, The identified linear model predicts the measured closed-loop response: example mouse (*r* = 0.83) shown; across mice per-mouse *r* = 0.81*/*0.76*/*0.83, group *r* = 0.80 ± 0.03. **f**, Single-trial controller anatomy (3 example FF + PI trials): measured Δ*F/F* , error, error integral, and light command (% of range). In well-controlled trials the error and its integral swing through zero and the integrator hunts symmetrically about target (anti-windup frames shaded). **g**, The resulting optimal per-ROI controller (mean of *n* = 3 mice, using the 0.75 Hz design criterion as in **b**): *∥k*_*p*_*∥, ∥k*_*i*_∥ and open-loop time constant *τ*. Every ROI is designable (20*/*20, 3 mice); the required gain tracks the local plant (*∥k*_*p*_∥ 12–56; plant DC gain −0.05 to −0.19; *τ* 0.41–0.77 s).

**Figure S6:**
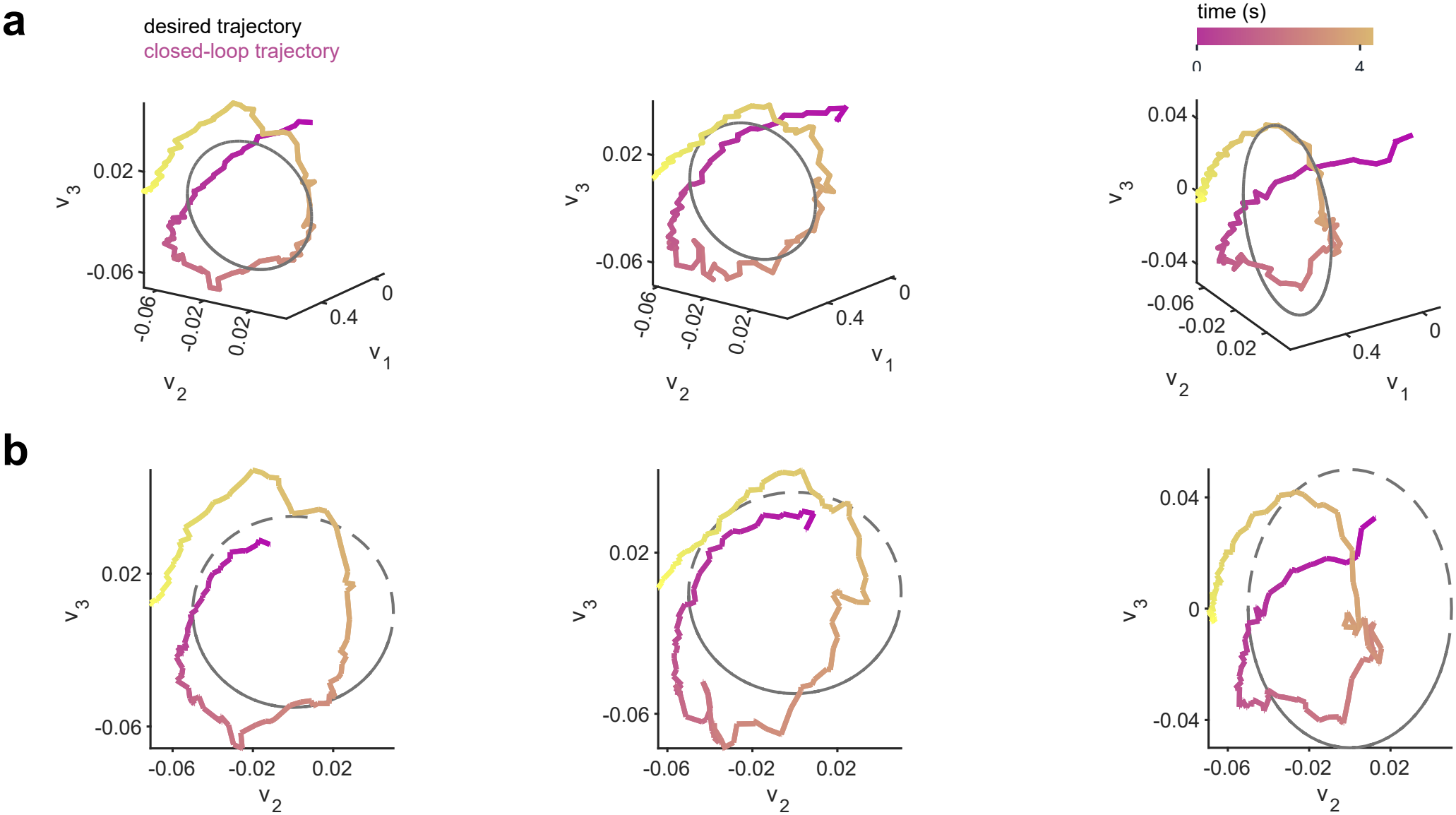
Single closed-loop trials in extended view. Real-time closed-loop control in single trials. **a**, Three further example single trials, as in Fig. 4k, shown individually in 3-D, in the three leading Gramian modes: measured trajectory (coloured by time) versus the target trajectory (dashed). **b**, The same trials projected onto the 2nd and 3rd controllability-Gramian eigenvectors.

## Appendix 1: Cortical controllability theory

### 1. Problem and System Definition

Here we address the following problems. Given a recurrent neural network model,

**Q1**. How do we compute a multidimensional input pattern in time in order to steer the neural network to target states and target trajectories?

**Q2**. Can the network be controlled to any target state?

In these notes we assume that the network is linear. Consider a linear recurrent neural network described by the following equation:

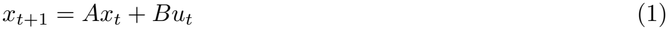

where:

- *x*_*t*_ *∈* ℝ^*n*^: is the state vector at time *t*,
- *u*_*t*_ *∈* ℝ^*m*^: is the input (control) vector at time *t*,
- *A ∈* ℝ^*n×n*^: is the state transition matrix,
- *B ∈* ℝ^*n×m*^: is the input matrix.

### 2 Q1: controlling a neural network to target trajectories

It is possible to derive in closed form the explicit expression for the state *x*_*t*_ in terms of the initial state *x*_0_ by recursively expanding (1):

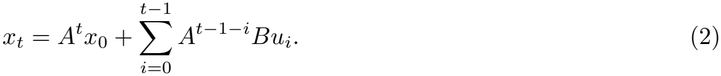

This equation decomposes the state evolution into:

- The free evolution *A*^*t*^*x*_0_, which is the system’s response without inputs.
- The forced response 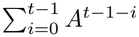 *Bu*_*i*_, due to the input sequence.

The controllability matrix at time *t* is defined by collecting the input-to-state mapping coefficients from Eq.2:

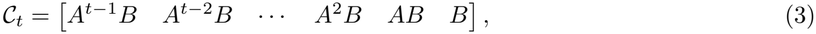

where C_*t*_ *∈* ℝ^*n×tm*^, with *n* the state dimension and *m* the input dimension. This allows the explicit state expression to be written compactly as:

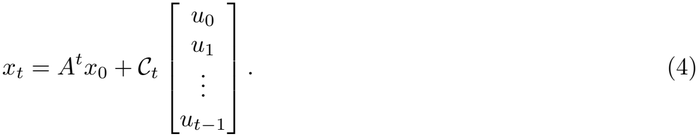

The system is said to be controllable at time *t* if C_*t*_ has full row rank, i.e. rank(C_*t*_) = *n*, meaning any state *x*_*t*_ can be reached from any initial state *x*_0_ via an appropriate choice of inputs *u*_0_, … , *u*_*t−*1_. This provides a way to answer question **Q1**., i.e., how to choose *u*_0_, … , *u*_*t−*1_ to drive the network from the initial state *x*_0_ to the target state *x*_*des*_.

Assuming that *A* is Schur stable (all eigenvalues are inside the unity circle), and that *t* is big enough such that the free evolution *A*^*t*^*x*_0_ can be neglected, the state reached by the input sequence *U* is:

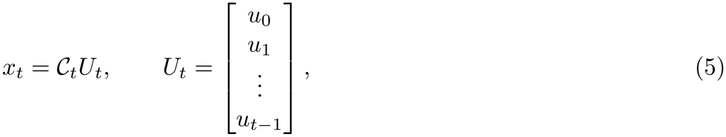

The minimum energy input required to reach a desired state *x*_des_ is obtained by solving:

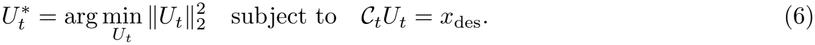

The solution to this equality-constrained problem is given by the minimum-norm pseudoinverse:

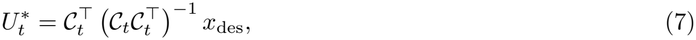

and the corresponding minimum energy is:

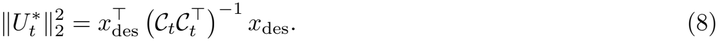

We now move to the case in which the target is not a state *x*_*t*_ but a trajectory, i.e. a collection of states in time 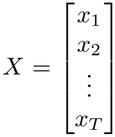. For a finite horizon *T* , we write the entire trajectory in matrix form by expanding (4) for all time steps:

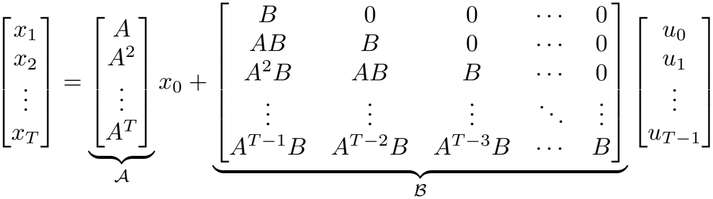

This can be compactly written as:

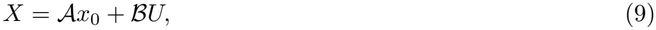

where *X ∈* ℝ^*nT*^ and *U ∈* ℝ^*mT*^ are stacked vectors of states (i.e. the full trajectory) and inputs, respectively. The compound vectorised form is a linear mapping that maps *U* , i.e., the multidimensional optogenetic input in a time horizon *T* , into *X*, i.e., the state trajectory in a time horizon *T* .

Given a desired trajectory *X*_desired_, and assuming *x*_0_ is known, the control input vector *U* that produces this trajectory can be found by solving:

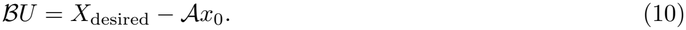

If ℬ is invertible:

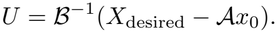

From now on, without loss of generality, we will assume *x*_0_ = 0 and solve the problem as the same optimisation as in (6), namely:

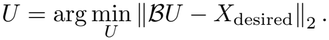

we show that this is a quadratic optimisation problem. Indeed:

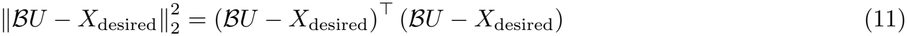

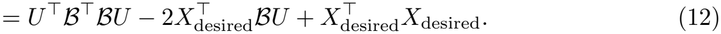

This is a quadratic function in *U* , of the standard form *U* ^*⊤*^*QU* + *c*^*⊤*^*U* + const, where *Q* = ℬ^*⊤*^ℬ *⪰* 0 is positive semi-definite. Since the objective is convex and differentiable, we can find the optimal *U* by setting the gradient to zero:

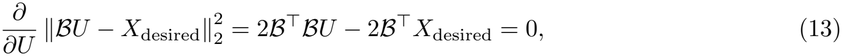

which yields the least-squares solution:

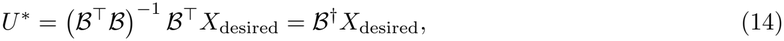

where ℬ^*†*^ denotes the Moore–Penrose pseudoinverse of ℬ.

We then add a constraint on the input energy, requiring that 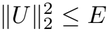 for some energy budget *E >* 0.

This leads to the regularised problem:

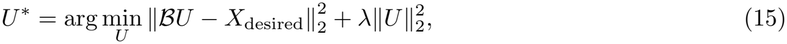

where *λ >* 0 is a regularisation parameter trading off tracking accuracy against input energy. Expanding the objective:

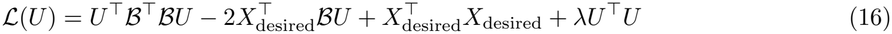

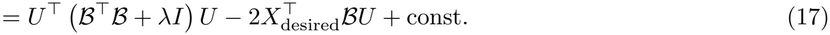

This remains a quadratic problem in *U* , now with *Q* = ℬ^*⊤*^ℬ + *λI ≻* 0, which is strictly positive definite for any *λ >* 0, guaranteeing a unique solution. Setting the gradient to zero:

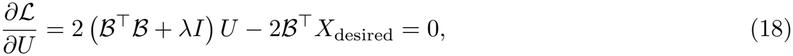

yielding the regularised least-squares solution:

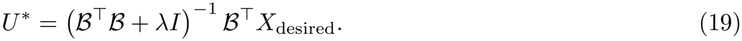

Unlike the unregularised case, the matrix ℬ^*⊤*^ℬ + *λI* is always invertible, so no pseudoinverse is required. In conclusion, this framework provides a way to compute the optimal input pattern to steer a neural network to a target trajectory.

### 3 Q2: the controllability Gramian

In the previous section we answered **Q1**. and showed how to steer a neural network to potentially any trajectory. However, this is not possible with maximal precision. The controllability of a network is limited by its own dynamics. Here, we answer **Q2**. and show that the network cannot be controlled to any target state with arbitrary precision. To do so we use the network’s controllability Gramian.

To steer the network to a target state *x*_*des*_, as shown before,

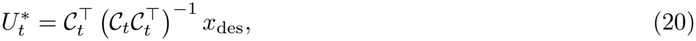

with corresponding minimum energy:

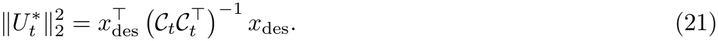

The matrix 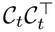 therefore encodes the energy cost of reaching any state *x*_des_, and is known as the controllability Gramian at time *t*:

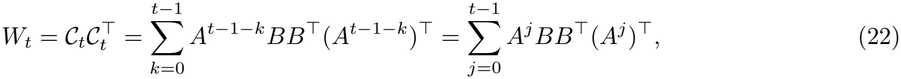

where the re-indexing *j* = *t* − 1 − *k* confirms that the Gramian is independent of the stacking order of *U*_*t*_, depending only on the system matrices *A* and *B*. Directions in state space where *W*_*t*_ is large correspond to states that are easy to reach (low energy cost), while directions where *W*_*t*_ is small correspond to states that are difficult to reach (high energy cost).

As *t* increases, the sum in (22) accumulates contributions from inputs further into the past. For Hurwitz-stable networks, this sum converges as *t* → ∞, and we define the infinite-time controllability Gramian:

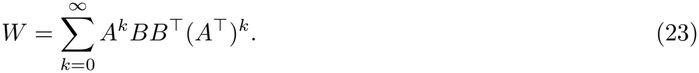

From this point forward, we assume that the system is stable and that the Gramian does not depend on time, replacing *W*_*t*_ with the infinite-time Gramian *W* defined in (23). It is also possible to show that *W* is the unique solution to the discrete Lyapunov equation:

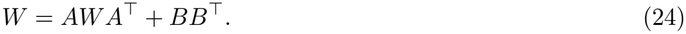

Since *W* is symmetric positive semi-definite, it admits an eigendecomposition:

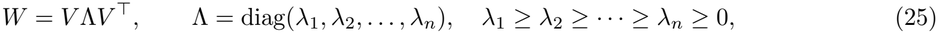

where the columns *v*_*i*_ of *V* are orthonormal eigenvectors and *λ*_*i*_ are the corresponding eigenvalues. Substituting into the energy expression:

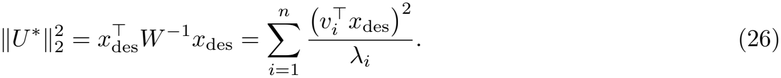

This decomposition has a geometric interpretation:

- The eigenvectors *v*_*i*_ define the principal directions of controllability in state space, i.e. the natural axes along which the network is easiest or hardest to control.
- The eigenvalues *λ*_*i*_ quantify the control energy along each direction: a large *λ*_*i*_ means the system is easily driven along *v*_*i*_ (low energy cost 1*/λ*_*i*_), while a small *λ*_*i*_ means driving the system along *v*_*i*_ is energetically expensive.
- If *λ*_*i*_ = 0 for some *i*, the direction *v*_*i*_ is unreachable, i.e. no finite input sequence can drive the state along that direction, and the system is not controllable.

Thus, the eigenspectrum of *W* provides a complete picture of the network’s controllability landscape: which directions of state space are accessible, and at what energetic cost.

## Appendix 2: Closed-loop controller design

This appendix expands the *Feedback controller* methods: the plant model, the single-area (SISO) design choices, and how the multi-area (MIMO) problem was reduced to them. Design analyses are illustrated in Supplementary Fig. 5.

### 1 Linear plant model

We model the widefield response as a discrete-time linear system,

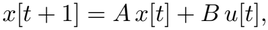

where *x ∈* ℝ^*N*^ collects the Δ*F/F* signals of the *N* regions of interest (ROIs) and *u* is the projector command.

*A* and *B* were identified per mouse by regression (see *Main*).

#### First-order approximation

The sampled dynamics are dominated by the calcium indicator, whose decay is slow (*∼*hundreds of ms) relative to the axonal and synaptic transmission that actually propagates a perturbation between areas (*∼*ms). At the frame rate that fast connectivity is unresolved: an input delivered to one area appears, within a single sample, already distributed across its downstream targets. We therefore absorb the inter-areal coupling into the static input matrix *B* and keep the recurrent term first-order, one calcium pole per area. Empirically the identified *A* is strongly diagonally dominant, consistent with this picture, so we approximate

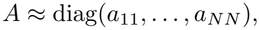

i.e. each area’s slow dynamics are self-contained and all cross-area structure lives in *B*.

### 2 Single-area (SISO) control

For a single controlled area *i* the plant reduces to the scalar first-order transfer function

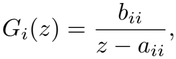

with 0 *< a*_*ii*_ *<* 1 (stable calcium decay) and *b*_*ii*_ *<* 0 (more inhibitory optogenetic input lowers Δ*F/F*).

#### Feedforward

The reference *r* and the open-loop command *u*_FF_ are computed offline from *G*_*i*_ so that, in the absence of model error, the state is driven onto the target: a transient ramp that brings Δ*F/F* from baseline to the desired level, followed by the sustaining input that holds it there. Feedforward does the bulk of the work; feedback corrects the residual model mismatch.

#### PI feedback

On-line the signal is EMA-filtered (*y*_filt_[*t*] = *α y*[*t*] + (1 − *α*) *y*_filt_[*t* − 1], *α* = 0.5) to suppress camera and hemodynamic noise before the error is formed. The proportional–integral command

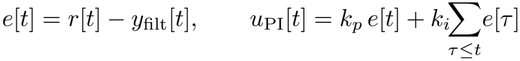

uses the standard *r* − *y* convention; because *b*_*ii*_ *<* 0, negative gains *k*_*p*_ *<* 0, *k*_*i*_ *<* 0 are required to close negative feedback. The command is bounded to the projector’s linear range, and integrator wind-up is prevented by freezing the error sum whenever the command is saturated and the error would push it further into the active bound,

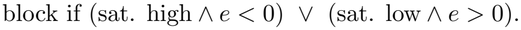

#### Gain selection

Gains were chosen by loop-shaping on *G*_*i*_ with a fixed 0.1 s actuation delay (used as a safety margin), using `pidtune` at a phase margin of 70° and a swept crossover frequency (Supplementary Fig. 5c,d). The plant is delay-limited, so the crossover, not the phase margin, is the effective aggressiveness knob: raising it trades a faster closed-loop bandwidth against a lower gain margin and a growing resonant peak, and beyond the delay ceiling the loop rings rather than diverges. We selected an interior operating point that settles cleanly without a limit cycle (Supplementary Fig. 5b), and confirmed that the identified model predicts the measured closed-loop response (Supplementary Fig. 5e).

### 3 Multi-area (MIMO) control

With *A* diagonal, the only coupling between areas is through *B*. If *B* were also diagonal the *N*-dimensional problem would separate exactly into *N* independent SISO loops. In general it does not, and two routes are available.

#### Ideal decoupling

Pre-multiplying the command by *B*^*−*1^, *u* = *B*^*−*1^*v*, turns the input map into the identity and renders the system exactly diagonal, so each channel *v*_*i*_ can be driven by its own SISO controller with no cross-talk. This is the theoretically clean solution, but *B* is ill-conditioned. Inversion amplifies identification noise and demands projector commands outside the linear range, so we did not deploy it.

#### Deployed controller

We instead treated the plant as if it were decoupled and ran a bank of the SISO controllers above, one per area, each acting on its own error component, identical to the single-area law applied channel-by-channel. The residual off-diagonal coupling then acts as a bounded disturbance on each loop. To keep every loop robust to it we detuned the SISO gains, trading closed-loop bandwidth for the stability margin established in the single-area design (Supplementary Fig. 5c), which was sized to absorb this coupling. This sacrifices the exactness of *B*^*−*1^ decoupling for a controller that stays inside the linear actuation range and is insensitive to errors in the identified *B*.

## References

[1] Mark M. Churchland, John P. Cunningham, Matthew T. Kaufman, Justin D. Foster, Paul Nuyujukian, Stephen I. Ryu, and Krishna V. Shenoy. Neural population dynamics during reaching. Nature, 487(7405):51–56, 2012. doi: 10.1038/nature11129.

[2] Krishna V. Shenoy, Maneesh Sahani, and Mark M. Churchland. Cortical control of arm movements: a dynamical systems perspective. Annual Review of Neuroscience, 36:337–359, 2013. doi: 10.1146/annurev-neuro-062111-150509.

[3] Valerio Mante, David Sussillo, Krishna V. Shenoy, and William T. Newsome. Context-dependent computation by recurrent dynamics in prefrontal cortex. Nature, 503(7474): 78–84, 2013. doi: 10.1038/nature12742.

[4] Rishidev Chaudhuri, Berk Gerçek, Biraj Pandey, Adrien Peyrache, and Ila Fiete. The intrinsic attractor manifold and population dynamics of a canonical cognitive circuit across waking and sleep. Nature Neuroscience, 22(9):1512–1520, 2019. doi: 10.1038/s41593-019-0460-x.

[5] Richard J Gardner, Erik Hermansen, Marius Pachitariu, Yoram Burak, Nils A Baas, Benjamin A Dunn, May-Britt Moser, and Edvard I Moser. Toroidal topology of population activity in grid cells. Nature, 602(7895):123–128, 2022. doi: 10.1038/s41586-021-04268-7.

[6] John E Lewis and William B Kristan Jr. A neuronal network for computing population vectors in the leech. Nature, 391(6662):76–79, 1998. doi: 10.1038/34172.

[7] Mark Stopfer, Vivek Jayaraman, and Gilles Laurent. Intensity versus identity coding in an olfactory system. Neuron, 39(6):991–1004, 2003.

[8] Juan A Gallego, Matthew G Perich, Lee E Miller, and Sara A Solla. Neural manifolds for the control of movement. Neuron, 94(5):978–984, 2017.

[9] Saurabh Vyas, Matthew D. Golub, David Sussillo, and Krishna V. Shenoy. Computation through neural population dynamics. Annual Review of Neuroscience, 43:249–275, 2020. doi: 10.1146/annurev-neuro-092619-094115.

[10] Mehrdad Jazayeri and Srdjan Ostojic. Interpreting neural computations by examining intrinsic and embedding dimensionality of neural activity. Current opinion in neurobiology, 70:113–120, 2021.

[11] Camden J MacDowell and Timothy J Buschman. Low-dimensional spatiotemporal dynamics underlie cortex-wide neural activity. Current Biology, 30(14):2665–2680.e8, 2020. doi: 10.1016/j.cub.2020.04.090.

[12] Simon Musall, Matthew T. Kaufman, Ashley L. Juavinett, Steven Gluf, and Anne K. Churchland. Single-trial neural dynamics are dominated by richly varied movements. Nature Neuroscience, 22(10):1677–1686, 2019. doi: 10.1038/s41593-019-0502-4.

[13] William E Allen, Isaac V Kauvar, Michael Z Chen, Ethan B Richman, Samuel J Yang, Ken Chan, Viviana Gradinaru, Benjamin E Deverman, Liqun Luo, and Karl Deisseroth. Global representations of goal-directed behavior in distinct cell types of mouse neocortex. Neuron, 94(4):891–907, 2017.

[14] James M Shine, Michael Breakspear, Peter T Bell, Kaylena A Ehgoetz Martens, Richard Shine, Oluwasanmi Koyejo, Olaf Sporns, and Russell A Poldrack. Human cognition involves the dynamic integration of neural activity and neuromodulatory systems. Nature neuroscience, 22(2):289–296, 2019.

[15] Angus Chadwick, Adil G Khan, Jasper Poort, Antonin Blot, Sonja B Hofer, Thomas D Mrsic-Flogel, and Maneesh Sahani. Learning shapes cortical dynamics to enhance integration of relevant sensory input. Neuron, 111(1):106–120.e10, 2023. doi: 10.1016/j.neuron.2022.10.001.

[16] Matthew G Perich, Devika Narain, and Juan A Gallego. A neural manifold view of the brain. Nature Neuroscience, 28(8):1582–1597, 2025.

[17] Sadra Sadeh and Claudia Clopath. Theory of neuronal perturbome in cortical networks. Proceedings of the National Academy of Sciences, 117(43):26966–26976, 2020. doi: 10.1073/pnas.2004568117.

[18] Selmaan N Chettih and Christopher D Harvey. Single-neuron perturbations reveal feature-specific competition in v1. Nature, 567(7748):334–340, 2019.

[19] Arseny Finkelstein, Kayvon Daie, Márton Rózsa, Ran Darshan, and Karel Svoboda. Connectivity underlying motor cortex activity during goal-directed behaviour. Nature, 649 (8096):416–422, 2026.

[20] I-Wen Chen, Chung Yuen Chan, Phillip Navarro, Vincent de Sars, Emiliano Ronzitti, Karim Oweiss, Dimitrii Tanese, and Valentina Emiliani. High-throughput synaptic connectivity mapping using in vivo two-photon holographic optogenetics and compressive sensing. Nature Neuroscience, 28(10):2141–2153, 2025.

[21] Marcus A Triplett, Marta Gajowa, Benjamin Antin, Masato Sadahiro, Hillel Adesnik, and Liam Paninski. Rapid learning of neural circuitry from holographic ensemble stimulation enabled by model-based compressed sensing. Nature Neuroscience, 28(10):2154–2165, 2025.

[22] Bharat B Biswal and Lucina Q Uddin. The history and future of resting-state functional magnetic resonance imaging. Nature, 641(8065):1121–1131, 2025.

[23] Karl J Friston. Functional and effective connectivity in neuroimaging: a synthesis. Human brain mapping, 2(1-2):56–78, 1994.

[24] Daniel J O’Shea, Lea Duncker, Werapong Goo, Xulu Sun, Saurabh Vyas, Eric M Trautmann, Ilka Diester, Charu Ramakrishnan, Karl Deisseroth, Maneesh Sahani, et al. Direct neural perturbations reveal a dynamical mechanism for robust computation. bioRxiv, pages 2022–12, 2022.

[25] Michael F Bolus, Adam A Willats, Christopher J Rozell, and Garrett B Stanley. State-space optimal feedback control of optogenetically driven neural activity. Journal of neural engineering, 18(3):036006, 2021.

[26] Nuo Li, Kayvon Daie, Karel Svoboda, and Shaul Druckmann. Robust neuronal dynamics in premotor cortex during motor planning. Nature, 532(7600):459–464, 2016.

[27] Kayvon Daie, Karel Svoboda, and Shaul Druckmann. Targeted photostimulation uncovers circuit motifs supporting short-term memory. Nature neuroscience, 24(2):259–265, 2021.

[28] Amit Vinograd, Aditya Nair, Joseph H Kim, Scott W Linderman, and David J Anderson. Causal evidence of a line attractor encoding an affective state. Nature, 634(8035):910–918, 2024.

[29] Sung Soo Kim, Hervé Rouault, Shaul Druckmann, and Vivek Jayaraman. Ring attractor dynamics in the drosophila central brain. Science, 356(6340):849–853, 2017.

[30] Yuxiao Yang, Shaoyu Qiao, Omid G Sani, J Isaac Sedillo, Breonna Ferrentino, Bijan Pesaran, and Maryam M Shanechi. Modelling and prediction of the dynamic responses of large-scale brain networks during direct electrical stimulation. Nature biomedical engineering, 5(4):324–345, 2021.

[31] Yuki Minai, Joana Soldado-Magraner, Matthew A Smith, and Byron M Yu. Miso: Optimizing brain stimulation to create neural population activity states. Advances in Neural Information Processing Systems, 37:24126–24149, 2024.

[32] Andrew Wagenmaker, Lu Mi, Marton Rozsa, Matthew S Bull, Karel Svoboda, Kayvon Daie, Matthew D Golub, and Kevin Jamieson. Active learning of neural population dynamics using two-photon holographic optogenetics. Advances in neural information processing systems, 37:31659–31687, 2024.

[33] Patrick T. Sadtler, Kristin M. Quick, Matthew D. Golub, Steven M. Chase, Stephen I. Ryu, Elizabeth C. Tyler-Kabara, Byron M. Yu, and Aaron P. Batista. Neural constraints on learning. Nature, 512(7515):423–426, 2014. doi: 10.1038/nature13665.

[34] Ta-Chu Kao and Guillaume Hennequin. Neuroscience out of control: control-theoretic perspectives on neural circuit dynamics. Current Opinion in Neurobiology, 58:122–129, 2019. doi: 10.1016/j.conb.2019.09.001.

[35] Shi Gu, Fabio Pasqualetti, Matthew Cieslak, Qawi K. Telesford, Alfred B. Yu, Ari E. Kahn, John D. Medaglia, Jean M. Vettel, Michael B. Miller, Scott T. Grafton, and Danielle S. Bassett. Controllability of structural brain networks. Nature Communications, 6:8414, 2015. doi: 10.1038/ncomms9414.

[36] Giacomo Barzon, Anandita De, Isaac Moran, Conner Carnahan, Luca Mazzucato, and Roozbeh Kiani. Control of cortical population activity with patterned microstimulation. bioRxiv, 2026. doi: 10.64898/2026.03.02.709018. Preprint.

[37] Logan Grosenick, James H. Marshel, and Karl Deisseroth. Closed-loop and activity-guided optogenetic control. Neuron, 86(1):106–139, 2015. doi: 10.1016/j.neuron.2015.03.034.

[38] Zihui Zhang, Lloyd E. Russell, Adam M. Packer, Oliver M. Gauld, and Michael Häusser. Closed-loop all-optical interrogation of neural circuits in vivo. Nature Methods, 15(12): 1037–1040, 2018. doi: 10.1038/s41592-018-0183-z.

[39] Jonathan P. Newman, Ming-fai Fong, Daniel C. Millard, Clarissa J. Whitmire, Garrett B. Stanley, and Steve M. Potter. Optogenetic feedback control of neural activity. eLife, 4: e07192, 2015. doi: 10.7554/eLife.07192.

[40] Boubker Zaaimi, M Turnbull, A Hazra, Yucan Wang, C Gandara, F McLeod, EE McDermott, E Escobedo-Cousin, A Shah Idil, RG Bailey, et al. Closed-loop optogenetic control of the dynamics of neural activity in non-human primates. Nature Biomedical Engineering, 7(4):559–575, 2023. doi: 10.1038/s41551-022-00945-8.

[41] Giuseppe P Gava, Laura Lefèvre, Tabitha Broadbelt, Stephen B McHugh, Vítor Lopesdos Santos, Demi Brizee, Katja Hartwich, Hanna Sjoberg, Pavel V Perestenko, Robert Toth, et al. Organizing the coactivity structure of the hippocampus from robust to flexible memory. Science, 385(6713):1120–1127, 2024. doi: 10.1126/science.adk9611.

[42] Pascha Matveev, Anna J. Li, Zhiwen Ye, Anna J. Bowen, Ximena Opitz-Araya, Jonathan T. Ting, and Nicholas A. Steinmetz. Simultaneous mesoscopic measurement and manipulation of mouse cortical activity. bioRxiv, 2024. doi: 10.1101/2024.11.01.621418. Preprint.

[43] Diana H Lim, Majid H Mohajerani, Jeffrey LeDue, Jamie Boyd, Shangbin Chen, and Timothy H Murphy. In vivo large-scale cortical mapping using channelrhodopsin-2 stimulation in transgenic mice reveals asymmetric and reciprocal relationships between cortical areas. Frontiers in neural circuits, 6:11, 2012.

[44] Seung Wook Oh, Julie A Harris, Lydia Ng, Brent Winslow, Nicholas Cain, Stefan Mihalas, Quanxin Wang, Chris Lau, Leonard Kuan, Alex M Henry, et al. A mesoscale connectome of the mouse brain. Nature, 508(7495):207–214, 2014.

[45] Stephen Boyd and Lieven Vandenberghe. Convex Optimization. Cambridge University Press, Cambridge, UK, 2004. doi: 10.1017/CBO9780511804441.

[46] Jorge Nocedal and Stephen J. Wright. Numerical Optimization. Springer, New York, 2nd edition, 2006. doi: 10.1007/978-0-387-40065-5.

[47] Marcello Massimini, Fabio Ferrarelli, Reto Huber, Steve K. Esser, Harpreet Singh, and Giulio Tononi. Breakdown of cortical effective connectivity during sleep. Science, 309 (5744):2228–2232, 2005. doi: 10.1126/science.1117256.

[48] Mikito Ogino, Daiki Sekizawa, Jun Kitazono, and Masafumi Oizumi. Designing optimal perturbation inputs for system identification in neuroscience. bioRxiv, 2025. doi: 10.1101/2025.03.02.641008. Preprint.

[49] Seonghoon Kim, Hyun-Seok Moon, Thi Ngoc Anh Vo, Chan-Hyun Kim, Geun Ho Im, Sungho Lee, Myunghwan Choi, and Seong-Gi Kim. Whole-brain mapping of effective connectivity by fMRI with cortex-wide patterned optogenetics. Neuron, 111(11):1732–1747.e6, 2023. doi: 10.1016/j.neuron.2023.03.002.

[50] John Kochalka, Anish Mitra, Alexander D. White, Yu Wang, Kaiwen Sheng, Yukun Alex Hao, Chandan Kadur, Charu Ramakrishnan, Melissa Hernandez, Wendy Wenderski, Ki Eun Po, Nadya Andini, Thomas R. Clandinin, Michael Z. Lin, Shaul Druckmann, and Karl Deisseroth. Causal and directional elements of global brain dynamics. bioRxiv, 2026. doi: 10.64898/2026.05.27.726039. Preprint.

[51] Katayun Cohen-Kashi Malina, Boaz Mohar, Akiva N. Rappaport, and Ilan Lampl. Local and thalamic origins of correlated ongoing and sensory-evoked cortical activities. Nature Communications, 7:12740, 2016. doi: 10.1038/ncomms12740.

[52] Simone Russo, Leslie D. Claar, Giulia Furregoni, Lydia C. Marks, Giri Krishnan, Flavia Maria Zauli, Gabriel Hassan, Michele Solbiati, Piergiorgio d’Orio, Ezequiel Mikulan, Simone Sarasso, Mario Rosanova, Ivana Sartori, Maxim Bazhenov, Andrea Pigorini, Marcello Massimini, Christof Koch, and Irene Rembado. Thalamic feedback shapes brain responses evoked by cortical stimulation in mice and humans. Nature Communications, 16: 3627, 2025. doi: 10.1038/s41467-025-58717-2.

[53] Elisa Tentori, George Kastellakis, Marta Maschietto, Alessandro Leparulo, Panayiota Poirazi, Davide Bernardi, Luca Mazzucato, Michele Allegra, and Stefano Vassanelli. Spontaneous dynamics predict the effects of targeted intervention in hippocampal neuronal cultures. bioRxiv, 2025. doi: 10.1101/2025.04.29.651327. Preprint.

[54] Adam M. Packer, Lloyd E. Russell, Henry W. P. Dalgleish, and Michael Häusser. Simultaneous all-optical manipulation and recording of neural circuit activity with cellular resolution in vivo. Nature Methods, 12(2):140–146, 2015. doi: 10.1038/nmeth.3217.

[55] Valentina Emiliani, Emilia Entcheva, Rainer Hedrich, Peter Hegemann, Kai R. Konrad, Christian Lüscher, Mathias Mahn, Zhuo-Hua Pan, Ruth R. Sims, Johannes Vierock, and Ofer Yizhar. Optogenetics for light control of biological systems. Nature Reviews Methods Primers, 2:55, 2022. doi: 10.1038/s43586-022-00136-4.

[56] Davide Folloni, Lennart Verhagen, Rogier B Mars, Elsa Fouragnan, Charlotte Constans, Jean-François Aubry, Matthew FS Rushworth, and Jérôme Sallet. Manipulation of subcortical and deep cortical activity in the primate brain using transcranial focused ultrasound stimulation. Neuron, 101(6):1109–1116, 2019.

[57] Simon Little, Alex Pogosyan, Spencer Neal, Baltazar Zavala, Ludvic Zrinzo, Marwan Hariz, Thomas Foltynie, Patricia Limousin, Keyoumars Ashkan, James FitzGerald, Alexander L. Green, Tipu Z. Aziz, and Peter Brown. Adaptive deep brain stimulation in advanced Parkinson disease. Annals of Neurology, 74(3):449–457, 2013. doi: 10.1002/ana.23951.

[58] Carina R. Oehrn, Stephanie Cernera, Lauren H. Hammer, Maria Shcherbakova, Jiaang Yao, Amelia Hahn, Sarah Wang, Jill L. Ostrem, Simon Little, and Philip A. Starr. Chronic adaptive deep brain stimulation versus conventional stimulation in Parkinson’s disease: a blinded randomized feasibility trial. Nature Medicine, 30(11):3345–3356, 2024. doi: 10.1038/s41591-024-03196-z.

[59] Keita Tamura, Pol Bech, Hidenobu Mizuno, Léa Veaute, Sylvain Crochet, and Carl CH Petersen. Cell-class-specific orofacial motor maps in mouse neocortex. Current Biology, 35 (6):1382–1390, 2025.

[60] Ken Y. Chan, Min J. Jang, Bryan B. Yoo, Alon Greenbaum, Namita Ravi, Wei-Li Wu, Luis Sánchez-Guardado, Carlos Lois, Sarkis K. Mazmanian, Benjamin E. Deverman, and Viviana Gradinaru. Engineered AAVs for efficient noninvasive gene delivery to the central and peripheral nervous systems. Nature Neuroscience, 20(8):1172–1179, 2017. doi: 10.1038/nn.4593.

[61] Gergely Silasi, Dongsheng Xiao, Matthieu P. Vanni, Andrew C. N. Chen, and Timothy H. Murphy. Intact skull chronic windows for mesoscopic wide-field imaging in awake mice. Journal of Neuroscience Methods, 267:141–149, 2016. doi: 10.1016/j.jneumeth.2016.04.012.

[62] Zengcai V. Guo, S. Andrew Hires, Nuo Li, Daniel H. O’Connor, Takaki Komiyama, Eran Ophir, Daniel Huber, Claudia Bonardi, Karin Morandell, Diego Gutnisky, Simon Peron, Ning-long Xu, James Cox, and Karel Svoboda. Procedures for behavioral experiments in head-fixed mice. PLoS ONE, 9(2):e88678, 2014. doi: 10.1371/journal.pone.0088678.

[63] Nuo Li, Susu Chen, Zengcai V. Guo, Han Chen, Yan Huo, Hidehiko K. Inagaki, Guang Chen, Courtney Davis, David Hansel, Caiying Guo, and Karel Svoboda. Spatiotemporal constraints on optogenetic inactivation in cortical circuits. eLife, 8:e48622, 2019. doi: 10.7554/eLife.48622.

[64] Bassam V. Atallah, William Bruns, Matteo Carandini, and Massimo Scanziani. Parvalbumin-expressing interneurons linearly transform cortical responses to visual stimuli. Neuron, 73(1):159–170, 2012. doi: 10.1016/j.neuron.2011.12.013.

[65] João Couto, Simon Musall, Xiaonan R. Sun, Anup Khanal, Steven Gluf, Shreya Saxena, Ian Kinsella, Taiga Abe, John P. Cunningham, Liam Paninski, and Anne K. Churchland. Chronic, cortex-wide imaging of specific cell populations during behavior. Nature Protocols, 16(7):3241–3263, 2021. doi: 10.1038/s41596-021-00527-z.

[66] Jun Zhuang, Lydia Ng, Derric Williams, Matthew Valley, Yang Li, Marina Garrett, and Jack Waters. An extended retinotopic map of mouse cortex. eLife, 6:e18372, 2017. doi: 10.7554/eLife.18372.

[67] Valery A. Kalatsky and Michael P. Stryker. New paradigm for optical imaging: temporally encoded maps of intrinsic signal. Neuron, 38(4):529–545, 2003. doi: 10.1016/S0896-627300286-1.

[68] Marina E. Garrett, Ian Nauhaus, James H. Marshel, and Edward M. Callaway. Topography and areal organization of mouse visual cortex. Journal of Neuroscience, 34(37):12587–12600, 2014. doi: 10.1523/JNEUROSCI.1124-14.2014.

[69] Thomas Kailath. Linear Systems. Prentice-Hall, Englewood Cliffs, NJ, 1980.

[70] Shi Gu, Richard F. Betzel, Marcelo G. Mattar, Matthew Cieslak, Philip R. Delio, Scott T. Grafton, Fabio Pasqualetti, and Danielle S. Bassett. Optimal trajectories of brain state transitions. NeuroImage, 148:305–317, 2017. doi: 10.1016/j.neuroimage.2017.01.003.

[71] Skipper Seabold and Josef Perktold. statsmodels: econometric and statistical modeling with python. In Proceedings of the 9th Python in Science Conference, pages 92–96, 2010. doi: 10.25080/Majora-92bf1922-011.

[72] Pauli Virtanen, Ralf Gommers, Travis E. Oliphant, Matt Haberland, Tyler Reddy, David Cournapeau, Evgeni Burovski, Pearu Peterson, Warren Weckesser, Jonathan Bright, Stéfan J. van der Walt, Matthew Brett, Joshua Wilson, K. Jarrod Millman, Nikolay Mayorov, Andrew R. J. Nelson, Eric Jones, Robert Kern, Eric Larson, C J Carey, İlhan Polat, Yu Feng, Eric W. Moore, Jake VanderPlas, Denis Laxalde, Josef Perktold, Robert Cimrman, Ian Henriksen, E. A. Quintero, Charles R. Harris, Anne M. Archibald, Antônio H. Ribeiro, Fabian Pedregosa, Paul van Mulbregt, and SciPy 1.0 Contributors. Scipy 1.0: fundamental algorithms for scientific computing in python. Nature Methods, 17(3):261–272, 2020. doi: 10.1038/s41592-019-0686-2.

[73] Nathan Mantel. The detection of disease clustering and a generalized regression approach. Cancer Research, 27(2):209–220, 1967.

[74] Yoav Benjamini and Yosef Hochberg. Controlling the false discovery rate: a practical and powerful approach to multiple testing. Journal of the Royal Statistical Society: Series B (Methodological), 57(1):289–300, 1995. doi: 10.1111/j.2517-6161.1995.tb02031.x.

